# Design and construction of synthetic receptor C-terminal SRC kinases, syn-CSKs, for open and closed loop control of SFK activity

**DOI:** 10.64898/2026.11.26.769486

**Authors:** Farnaz Naeemikia, Ashley Booth, Lucy Klempen, Justin R. Pritchard

## Abstract

Src family kinases (SFKs) are cytoplasmic tyrosine kinases that transduce receptor-proximal signals from immunoreceptors, growth factor receptors, integrins, and adhesion molecules to phosphorylation cascades controlling proliferation, differentiation, migration, and effector function. SFK activity is tightly regulated by inhibitory phosphorylation at its C-terminus by the C-terminal Src kinase (CSK). We reasoned that engineering direct control over CSK could therefore provide a general strategy for ligand-gated negative regulation of SFK-dependent signaling in a variety of contexts. In immune cells and cell therapies, both efficacy and the eventual safety signals like cytokine release syndrome are SFK dependent. Towards creating safety switches that maintain efficacious SFK signaling while preventing the over stimulation that can lead to side effects, we show that forced dimerization of CSK is sufficient to increase inhibitory SFK phosphorylation. We exploit this property of CSK to engineer a family of synthetic ligand gated tyrosine kinase receptors for both open and closed-loop control of hyperactive SFK signaling. To our knowledge, this is the first instance of re-engineering a cytoplasmic tyrosine kinase into a synthetic transmembrane tyrosine kinase receptor. Activation of our engineered CSK temporarily applies a brake to SFK signaling, subsequent inflammatory cytokine production and CAR- and TCR-mediated cytotoxicity. Because these receptors act on the shared proximal SFK signaling node, the same CSK-based control architecture creates a humanized, bolt-on negative regulator of SFK signaling with potential future applications in approved and investigational cell therapies.

## Introduction

Tyrosine kinases fall into two broad classes defined by their cellular localization and mechanisms of activation. Receptor tyrosine kinases span the plasma membrane, sensing extracellular ligands through their ectodomains and activating intracellular kinase domains through ligand-induced proximity and trans-phosphorylation. Non-receptor tyrosine kinases are cytoplasmic and are regulated predominantly through intramolecular allostery, including SH2 and SH3 domain interactions, activation-loop phosphorylation, and regulatory tail folding^1^. This organizational divide has shaped the design space of synthetic biology. Chimeric antigen receptors (CARs)^2^, synNotch receptors^3^, and related platforms engineer extracellular recognition while coupling these inputs to membrane-proximal signaling domains derived from natural receptors. More recently, orthogonal circuits have used engineered kinases to phosphorylate synthetic intracellular substrates^4^. However, synthetic receptors that directly couple extracellular or chemical inputs to the activity of an endogenous cytoplasmic tyrosine kinase remained largely unexplored.

The Src family kinases (SFKs) are receptor-proximal cytoplasmic kinases that transduce signals from immunoreceptors, growth factor receptors, integrins, adhesion molecules, and other receptor classes across diverse mammalian cell types. Their negative regulation is controlled by the unique C-terminal Src kinase (CSK). CSK phosphorylates the conserved C-terminal inhibitory tyrosine of SFKs, including Y505 in LCK and Y527 in Src, promoting intramolecular SH2 engagement and stabilizing the kinase in a closed, autoinhibited conformation^5–9^. This phosphorylation therefore provides a central biochemical brake on SFK activity. CSK activity is regulated through several allosteric mechanisms, including SH2-mediated interactions with the membrane-associated scaffold Cbp/PAG^10–12^, and both purified-protein and cell-based evidence suggest that CSK may also be regulated by dimerization. Purified CSK forms homodimers through an SH3-SH3 interface that overlaps the phosphatase-binding footprint, homodimerization has also been detected in Jurkat T cells in competition with PTPN22 binding, and SH3-domain mutations that selectively impair homodimerization reduce the negative-regulatory function of CSK in cells^13,14^. The PTPN22 PEST peptide engages that same SH3 surface^15^. The pseudokinase Pragmin may also promote an active CSK conformation associated with dimerization^16,17^. Forced proximity is a well-established mechanism for activating other cytoplasmic tyrosine kinases, as illustrated by oncogenic kinase fusions including TEL-ABL^18^, TEL-JAK2^19,20^, EML4-ALK^21^, and BCR-ABL^22^. However, whether forced dimerization of CSK itself is sufficient to activate its inhibitory catalytic function against endogenous SFK substrates has not been directly tested. We therefore hypothesized that inducible CSK dimerization could provide both a tool for controlling SFK signaling and a foundation for engineering synthetic inhibitory receptors.

One potential motivation for negatively regulating SFK activity on demand is to improve the controllability and potential safety of engineered cell therapies. CAR-T and TCR-engineered therapies can induce excessive activation of the same signaling pathways required for therapeutic function. Cytokine release syndrome (CRS)^23–28^, a common toxicity of these therapies, is characterized by systemic inflammation and elevated inflammatory cytokines, including IL-6. Pharmacological inhibition of SFK signaling provides evidence that this pathway is tractable: dasatinib can rapidly suppress CAR-T activation and cytokine production, but systemic kinase inhibition lacks T-cell specificity and can produce off-target toxicities, including pleural effusions^29–33^. Other approaches also involve tradeoffs. Corticosteroids broadly suppress immune responses and may compromise efficacy^34^, IL-6 antibodies cannot enter the CNS^25^ and genetic kill switches irreversibly eliminate the therapeutic cell population^35,36^. These limitations motivate reversible approaches that directly regulate intracellular signaling within the engineered cell^37^. In T cells, LCK initiates TCR and CAR signaling by phosphorylating receptor ITAMs and enabling downstream signaling through ZAP-70, LAT, and transcriptional programs controlling cytokine production and effector function^38–41^. CSK-mediated inhibitory phosphorylation of LCK at Y505 therefore provides a proximal point for suppressing T-cell activation^7,42^. A possible solution is a synthetic CSK receptor in which CSK kinase activity is gated by an external input, reverses when that input is removed, and regulates signaling independently of the activating receptor architecture. Such a system could also be input-reprogrammable. In particular, coupling CSK activation to an inflammatory cytokine such as IL-6 could create a closed-loop circuit in which a microenvironmental signal associated with excessive immune activation directly engages an intracellular inhibitory program. Such an architecture could potentially serve as an autonomous feedback or safety mechanism in engineered cell therapies. Here, we report the engineering of such a system. We show that forced dimerization of the CSK kinase domain is sufficient to increase inhibitory phosphorylation of LCK in T cells and exploit this property to construct synthetic inhibitory tyrosine kinase receptors. Chemically gated CSK receptors reversibly suppress T-cell activation through both TCRs and CARs and also function in NK-92 cells, demonstrating control of SFK-dependent activation across distinct receptor and cellular contexts. We then replace the chemical dimerization module with extracellular IL-6-sensing domains, converting the system into a cytokine-gated transmembrane receptor in which IL-6 activates CSK-dependent inhibitory signaling. Together, these results establish CSK as an engineerable inhibitory signaling node and introduce open- and closed-loop architectures for reversible, ligand-gated control of SFK-dependent cellular activity, with potential future applications as control and safety modules for engineered cell therapies. We refer to this family of engineered receptors collectively as synthetic C-terminal Src kinases, or syn-CSKs.

### Forced dimerization of CSK drives inhibitory phosphorylation of LCK

We first asked whether forced dimerization of the CSK kinase domain is sufficient to activate its endogenous inhibitory function. To test this, we engineered an intracellular CSK receptor for the chemical dimerizer AP20187, termed inCSKdim, consisting of an N-terminal myristoylation sequence for membrane localization, tandem FKBP12(F36V) dimerization domains responsive to the chemical dimerizer AP20187, and the CSK kinase domain (Fig. 1A; Supplementary Fig. 1A). Jurkat T cells expressing inCSKdim were treated with AP20187 and evaluated for CSK activation. Chemical dimerization increased phosphorylation of CSK at Y304, a site associated with enhanced CSK catalytic activity, as measured by flow cytometry (Fig. 1B). Immunoblotting further confirmed that AP20187 increased pCSK-Y304 at the expected molecular weight of approximately 80 kDa for the synthetic protein following dimerizer treatment (Fig. 1C). Extending testing to CSK-knockdown Jurkat cells (shCSK), we observed a loss of endogenous p-CSK-Y304 and dimerization induced phosphorylation of Y-304 on the synthetic receptor after depletion of the endogenous protein, suggesting that it is independent of the endogenous allele. This suggested that activation of dimerization through the widely used FKBP12(F36V) domain induces p-CSK-Y304 on the synthetic receptor.

**Figure 1.**
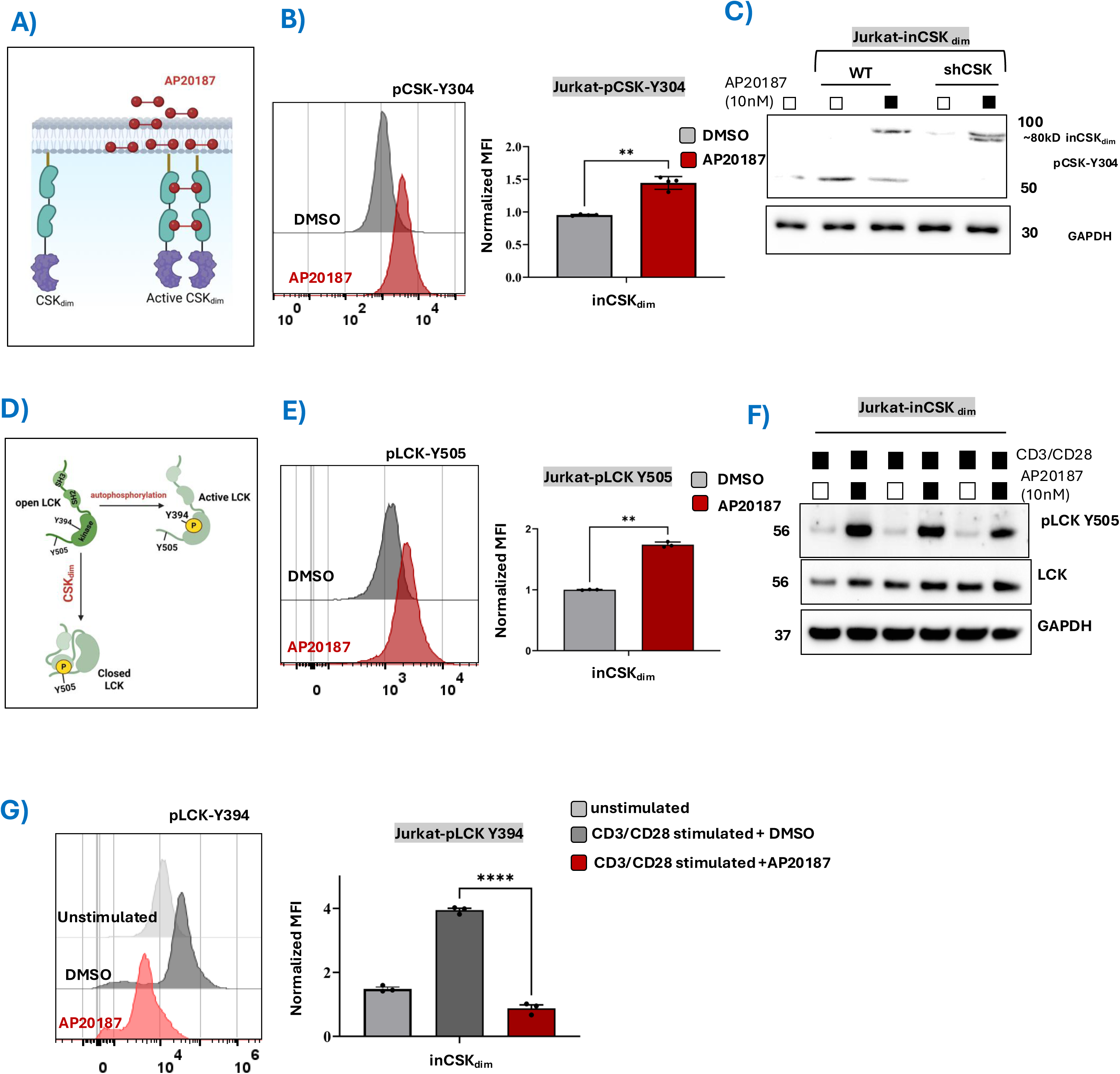
Forced dimerization of CSK drives inhibitory phosphorylation of LCK. **A)** Schematic of the intracellular CSK dimerization receptor (inCSKdim). The construct is localized to the plasma membrane through an N-terminal myristoylation sequence, and AP20187 induces proximity of the FKBP12(F36V)-containing CSK kinase domains. **B)** Intracellular phospho-flow analysis of pCSK-Y304 in inCSKdim-expressing Jurkat cells treated with DMSO or 10 nM AP20187. Representative histograms and normalized median fluorescence intensity (MFI) are shown. Data are mean ± s.e.m. (n = 4); two-tailed t-test, **P < 0.01. **C)** Immunoblot analysis of pCSK-Y304 in inCSKdim-expressing Jurkat cells in WT and CSK-knockdown (shCSK) backgrounds following treatment with DMSO or 10 nM AP20187. AP20187 increased phosphorylation of the exogenous inCSKdim construct at its expected molecular weight of approximately 80 kDa. Reduced endogenous CSK background in shCSK cells allows the phosphorylated exogenous construct to be more clearly distinguished. GAPDH serves as a loading control. **D)** Schematic of LCK regulation. Autophosphorylation at Y394 is associated with active LCK, whereas CSK-mediated phosphorylation of the C-terminal Y505 promotes the closed, autoinhibited LCK conformation. **E)** Intracellular phospho-flow analysis of pLCK-Y505 in inCSKdim-expressing Jurkat cells treated with DMSO or 10 nM AP20187. Representative histograms and normalized MFI are shown. Data are mean ± s.e.m. (n = 3); two-tailed t-test, **P < 0.01. **F)** Immunoblot analysis of inCSKdim-expressing Jurkat cells following CD3/CD28 stimulation in the presence or absence of 10 nM AP20187. Blots were probed for pLCK-Y505, total LCK, and GAPDH. **G)** Intracellular phospho-flow analysis of pLCK-Y394, a marker of active LCK, in unstimulated Jurkat cells and CD3/CD28-stimulated cells treated with DMSO or 10 nM AP20187. Representative histograms and normalized MFI are shown. Data are mean ± s.e.m. (n = 3); one-way ANOVA with Šídák’s multiple-comparisons test, ****P < 0.0001.

We next examined whether dimerized inCSKdim could negatively regulate endogenous LCK, a proximal Src family kinase that initiates signaling downstream of both TCRs and CARs. LCK activity is controlled by phosphorylation at two major regulatory sites: the inhibitory C-terminal Y505 site and the A-loop Y394, which is a direct marker of active LCK. CSK phosphorylates LCK at Y505, promoting intramolecular SH2 engagement and stabilization of the closed, autoinhibited LCK conformation (Fig. 1D). Consistent with this mechanism, in the presence of TCR stimulations, the treatment of inCSKdim-expressing Jurkat cells with 10 nM AP20187 increased phosphorylation of endogenous LCK at Y505, as measured by flow cytometry and western blots (Fig. 1E; Supplementary Fig. 1B).

To further determine whether this effect depended upon forced CSK dimerization or potentially multimerization, we compared the CSK kinase-domain control with constructs containing one or two FKBP12(F36V) dimerization domains. Addition of AP20187 induced pLCK-Y505 in the dimerizable or multimerizable CSK constructs to a similar degree, whereas the CSK kinase-domain control showed no response to the chemical dimerizer (Supplementary Fig. 1C). Immunoblotting independently confirmed increased pLCK-Y505 following AP20187 treatment in the dimerizable constructs (Supplementary Fig. 1D). These results indicate that chemically induced CSK proximity (likely dimerization alone) is sufficient to drive inhibitory phosphorylation of an endogenous SFK substrate.

We next asked whether inCSKdim could maintain inhibitory control over LCK during active receptor signaling. Jurkat cells were stimulated with CD3/CD28 to activate TCR signaling in the presence or absence of AP20187. Despite CD3/CD28 stimulation, activation of inCSKdim increased pLCK-Y505, demonstrating that CSK dimerization can promote inhibitory phosphorylation of LCK even in the presence of an activating receptor signal (Fig. 1F).

Because phosphorylation of LCK at Y394 directly reflects the active kinase state, we next examined whether increased inhibitory phosphorylation at Y505 was accompanied by suppression of LCK phosphorylation at Y394. CD3/CD28 stimulation strongly increased pLCK-Y394 compared with unstimulated cells. In contrast, addition of AP20187 to CD3/CD28-stimulated inCSKdim cells significantly reduced pLCK-Y394 (Fig. 1G). This reduction was also observed across AP20187 concentrations in the dimerizable CSK constructs (Supplementary Fig. 1E).

Together, these results suggest that forced dimerization of the CSK kinase domain is sufficient to increase CSK phosphorylation, drives inhibitory phosphorylation of endogenous LCK at Y505, and controls the phosphorylation of LCK at Y394. These findings establish inducible CSK dimerization as an engineered strategy for controlling the proximal SFK signaling node.

### inCSKdim reversibly controls TCR- and CAR-driven cytokine production

Having established that inCSKdim activation increases inhibitory pLCK-Y505 and controls active pLCK-Y394, we next asked whether this signaling regulation propagates downstream to temporarily control T-cell effector responses. Both endogenous TCR engagement and synthetic CAR activation converge on LCK-dependent signaling pathways that drive transcriptional activation and cytokine production (Fig. 2A). In CD3/CD28-stimulated Jurkat cells, AP20187 suppressed IL-2 production in inCSKdim-expressing cells but not in WT cells, while shLCK cells confirmed the dependence of this readout on LCK (Fig. 2B).

**Figure 2.**
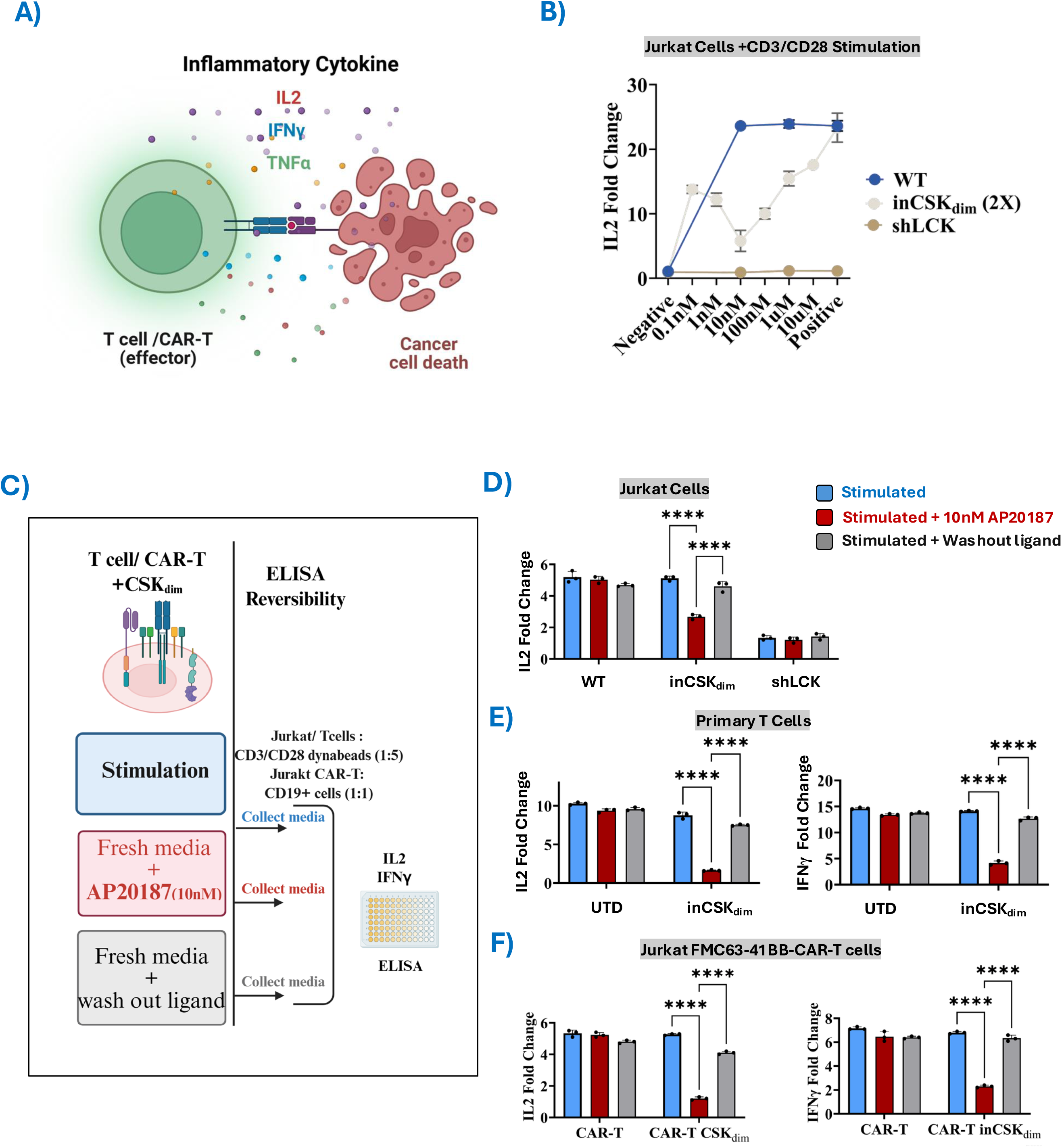
inCSKdim reversibly controls TCR- and CAR-driven cytokine production. **A)** Schematic representation of TCR- and CAR-driven cytokine responses. Both endogenous TCR engagement and synthetic CAR activation converge on LCK-dependent signaling pathways that drive transcriptional activation, effector function, and cytokine secretion. **B)** AP20187 dose-response analysis of IL-2 production in CD3/CD28-stimulated WT, inCSKdim(2X)-expressing, and shLCK Jurkat T cells. IL-2 is plotted as fold change. inCSKdim-expressing cells showed maximal suppression near 10 nM AP20187, followed by reduced inhibition at higher concentrations, consistent with a hook effect associated with chemically induced dimerization. **C)** Schematic of the activation-and-washout experimental design. Cells were analyzed following stimulation alone, stimulation in the continuous presence of 10 nM AP20187, or AP20187 treatment followed by addition of a competitive B/B Washout Ligand. **D)** ELISA quantification of IL-2, plotted as fold change, in WT, inCSKdim-expressing, and shLCK Jurkat cells following CD3/CD28 stimulation under the conditions described in (C). **E)** ELISA quantification of IL-2 and IFNγ production in primary human T cells expressing inCSKdim following CD3/CD28 stimulation, AP20187 treatment, and ligand washout. **F)** ELISA quantification of IL-2 and IFNγ production in Jurkat cells expressing an FMC63-41BB-CD3ζ CAR with or without inCSKdim following co-culture with CD19+ target cells. Data are mean ± s.e.m.; statistical comparisons are indicated in the figure, ****P < 0.0001.

We also examined whether inCSKdim-mediated inhibition was reversible. We established an activation-and-washout protocol in which stimulated cells were treated with 10 nM AP20187 and subsequently exposed to a competitive B/B Washout Ligand to disrupt chemically induced dimerization (Fig. 2C). In CD3/CD28-stimulated Jurkat cells, AP20187 selectively suppressed IL-2 production in inCSKdim-expressing cells, whereas ligand washout restored cytokine production toward stimulated control levels (Fig. 2D). In contrast, LCK-knockdown cells remained poorly responsive to stimulation, consistent with the central role of LCK in TCR-driven cytokine production.

Then we extended this analysis to primary human T cells. Activation of inCSKdim suppressed both IL-2 and IFNγ secretion following CD3/CD28 stimulation, whereas ligand washout restored cytokine production toward the stimulated state (Fig. 2E). Similar reversible regulation was observed during CAR signaling. In FMC63-41BB-CD3ζ CAR-T cells stimulated with CD19+ BV173 target cells, AP20187 markedly reduced IL-2 and IFNγ secretion, and cytokine production recovered following ligand washout (Fig. 2F).

Finally, we characterized inCSKdim-mediated cytokine suppression across a broader AP20187 concentration range. IL-2 production showed maximal suppression near 10 nM AP20187, whereas inhibition decreased at higher concentrations, consistent with the hook effect characteristic of chemically induced dimerization systems (Fig. 2B). Intracellular cytokine staining further confirmed that 10 nM AP20187 directly reduced IL-2, TNFα, and IFNγ production within CAR-activated Jurkat effector cells (Supplementary Fig. 2A).

Finally, we also examined whether inhibition at the proximal LCK signaling node propagated to downstream transcriptional programs (Supplementary Fig. 3A). Activation of inCSKdim with 10 nM AP20187 strongly reduced NFAT- and IL-2 promoter-driven reporter activity following CD3/CD28 stimulation (Supplementary Fig. 3B). Similar suppression was observed following blinatumomab-mediated TCR engagement with CD19+ target cells (Supplementary Fig. 3C) and in FMC63-41BB-CD3ζ CAR-expressing Jurkat cells stimulated with CD19+ targets (Supplementary Fig. 3D). These findings demonstrate that inCSKdim-mediated inhibition of LCK propagates from proximal signaling to downstream transcriptional activation across both TCR- and CAR-driven responses.

These results demonstrate that inCSKdim provides inducible and reversible control of TCR- and CAR-driven cytokine responses and controls downstream transcriptional activation. By acting at the shared proximal LCK/SFK signaling node, inCSKdim can regulate distinct activating receptor architectures without requiring redesign of the activating receptor.

### inCSKdim is a reversible switch that temporarily controls CAR and TCR driven cytotoxicity

Excessive immune-cell activation during antigen engagement can contribute to toxicities such as cytokine release syndrome (CRS), in which sustained effector activity and inflammatory cytokine production amplify systemic immune activation. To function as a reversible control mechanism with potential application in such settings, an engineered circuit should be capable of temporarily suppressing target-cell killing during continued antigen engagement. We therefore tested whether inCSKdim activation could provide a reversible pause in cytotoxic effector function.

We evaluated inCSKdim-mediated suppression of cytotoxicity across three distinct targeting modalities: endogenous TCR/CD3 engagement through the CD3/CD19 bispecific engager blinatumomab, synthetic FMC63 CAR-T cells, and FMC63 CAR-NK-92 cells.

In T cells co-cultured with CD19+ BV173 or RAJI targets in the presence of blinatumomab, AP20187 reduced TCR-driven target-cell lysis, with maximal suppression at 10 nM (Fig. 3A). The biphasic dose-response was consistent with the hook effect observed in earlier signaling and cytokine experiments and further supported a dependence on chemically induced CSK proximity. Representative flow cytometry plots similarly showed increased recovery of surviving CD19+ target cells at 10 nM AP20187 (Supplementary Fig. 4A). To support quantification of these cytotoxicity assays, we also established a flow cytometry gating strategy that resolved viable effector cells, surviving target cells, and effector-target conjugates, enabling measurement of target-cell recovery across experimental conditions (Supplementary Fig. 4B).

**Figure 3.**
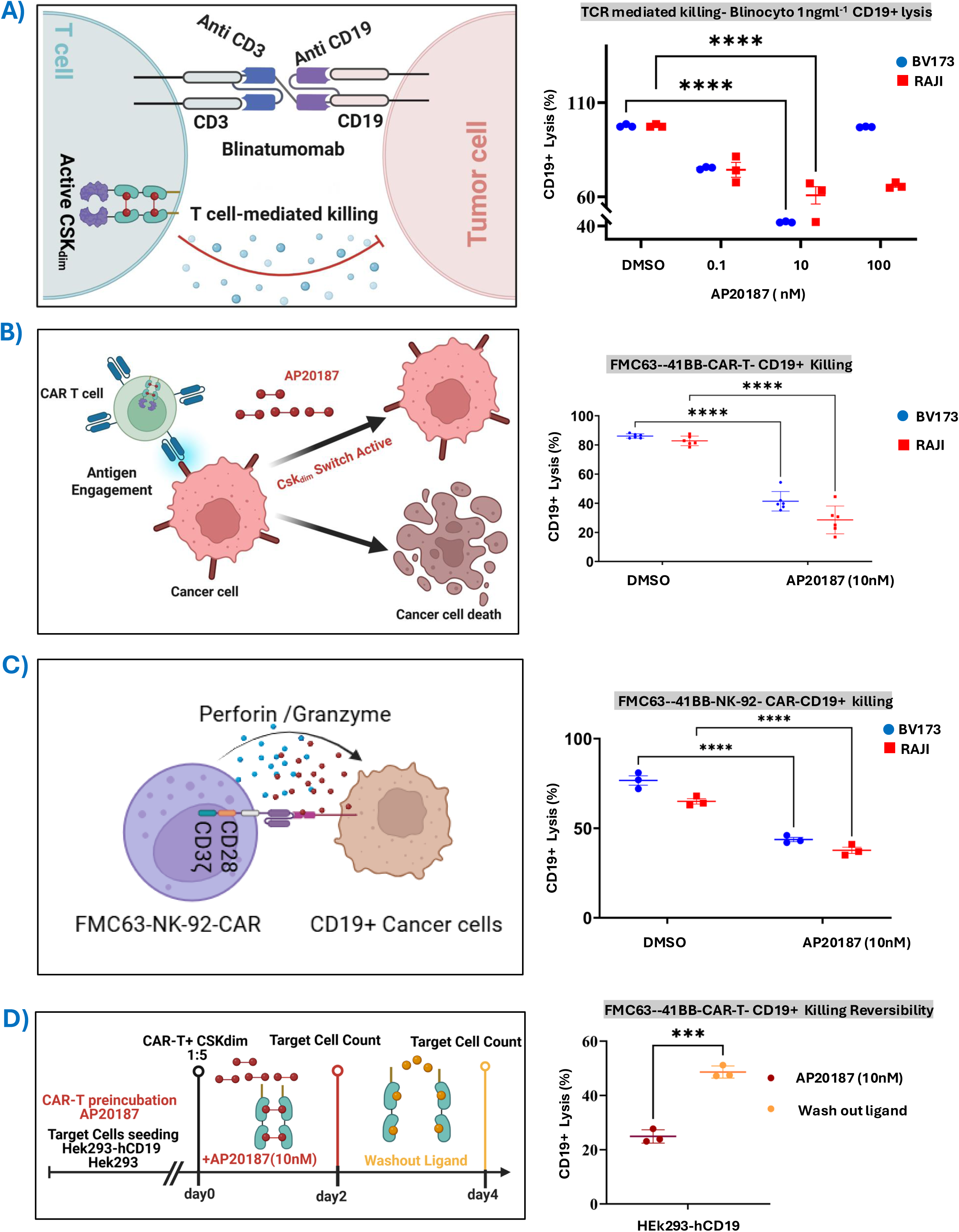
CSKdim reversibly controls CAR- and TCR-driven cytotoxicity across effector cell lineages. **A)** TCR-mediated killing. Left: Schematic of endogenous TCR engagement via blinatumomab. Right: Flow cytometry-based quantification of specific lysis. CSKdim-expressing primary T cells were co-cultured with CD19+ targets (BV173, RAJI) and 1 ng/mL blinatumomab across an AP20187 dose-response, demonstrating maximal cytolytic suppression at 10 nM. **B)** CAR-T cell-mediated killing. Specific lysis of CD19+ targets and CD19- controls (K562) by primary human T cells expressing an FMC63-CAR and CSKdim ± 10 nM AP20187. **C)** CAR-NK cell-mediated killing. Specific lysis of CD19+ targets by FMC63-CAR-NK-92 cells co-expressing CSKdim ± 10 nM AP20187. **D)** Reversibility of cytolytic suppression. Left: Schematic of the longitudinal washout assay. CAR-T cells were pre-incubated with 10 nM AP20187 and co-cultured with adherent HEK293-hCD19 targets. At day 2, AP20187 was displaced with a Washout Ligand. Right: Quantification of % CD19+ lysis demonstrating recovered killing capacity at day 4. For all panels: Data are mean ± s.e.m. (n =3 replicates). Statistical significance determined by ANOVA or two-tailed t-tests; * P < 0.05, *** P < 0.001, **** P < 0.0001.

We next tested whether this control extended to synthetic CAR signaling. Activation of inCSKdim with 10 nM AP20187 markedly reduced target-cell killing by FMC63-41BB-CD3ζ CAR-T cells (Fig. 3B). Because CAR-mediated activation in NK cells also depends on proximal SFK signaling, we evaluated the same circuit in FMC63-CAR-NK-92 cells. AP20187 similarly reduced CAR-NK-92-mediated killing of CD19+ targets (Fig. 3C), demonstrating that inducible CSK activation can temporarily suppress cytotoxic function in a ligand dependent manner across distinct immune effector-cell contexts, emphasizing its potential as a future “bolt-on” controller.

A major advantage over kill switches is that our system should allow the T-cells to regain the ability to secrete cytokines and kill cancer cells when the toxicity has resolved. We next tested whether cytotoxic suppression was reversible. inCSKdim-expressing CAR-T cells were pretreated with 10 nM AP20187 and co-cultured with adherent HEK293-hCD19 target cells. Following suppression of target-cell killing, the dimerizer was displaced with a competitive B/B Washout Ligand. CAR-T cytotoxicity significantly recovered following ligand washout compared with continuous inCSKdim activation (Fig. 3D), demonstrating that suppression of cytotoxic function is reversible.

Collectively, these results establish inCSKdim as an inducible and reversible regulator of SFK-dependent cytotoxicity across TCR-, CAR-T-, and CAR-NK-mediated activation. This open-loop architecture enables externally controlled suppression and subsequent recovery of immune-cell effector function and may provide a foundation for reversible control strategies in engineered cell therapies, including potential future applications in managing excessive immune activation.

### An IL-6-gated single-chain CSK receptor couples extracellular cytokine sensing to inhibition of SFK signaling and CAR-T function

Having established chemically inducible CSK as a reversible open-loop regulator of TCR- and CAR-dependent activity, we next asked whether CSK could instead be gated by an extracellular cytokine input. We selected IL-6 as a model inflammatory signal because of its strong association with cytokine release syndrome (CRS) and its potential to form a closed loop controller for microenvironmentally released IL-6^43,44^. We engineered a series of transmembrane CSK receptors that progressively replaced chemical dimerization with IL-6-dependent association (Fig. 4A). These included an extracellular chemically inducible CSK receptor (exCSKdim), a two-chain IL-6-responsive synthetic inhibitory receptor (SIR) potentially capable of heterodimerizing, and a single-chain inhibitory receptor (scIR) that combines IL-6Rα- and gp130-derived sensing elements with the intracellular CSK kinase domain.

**Figure 4.**
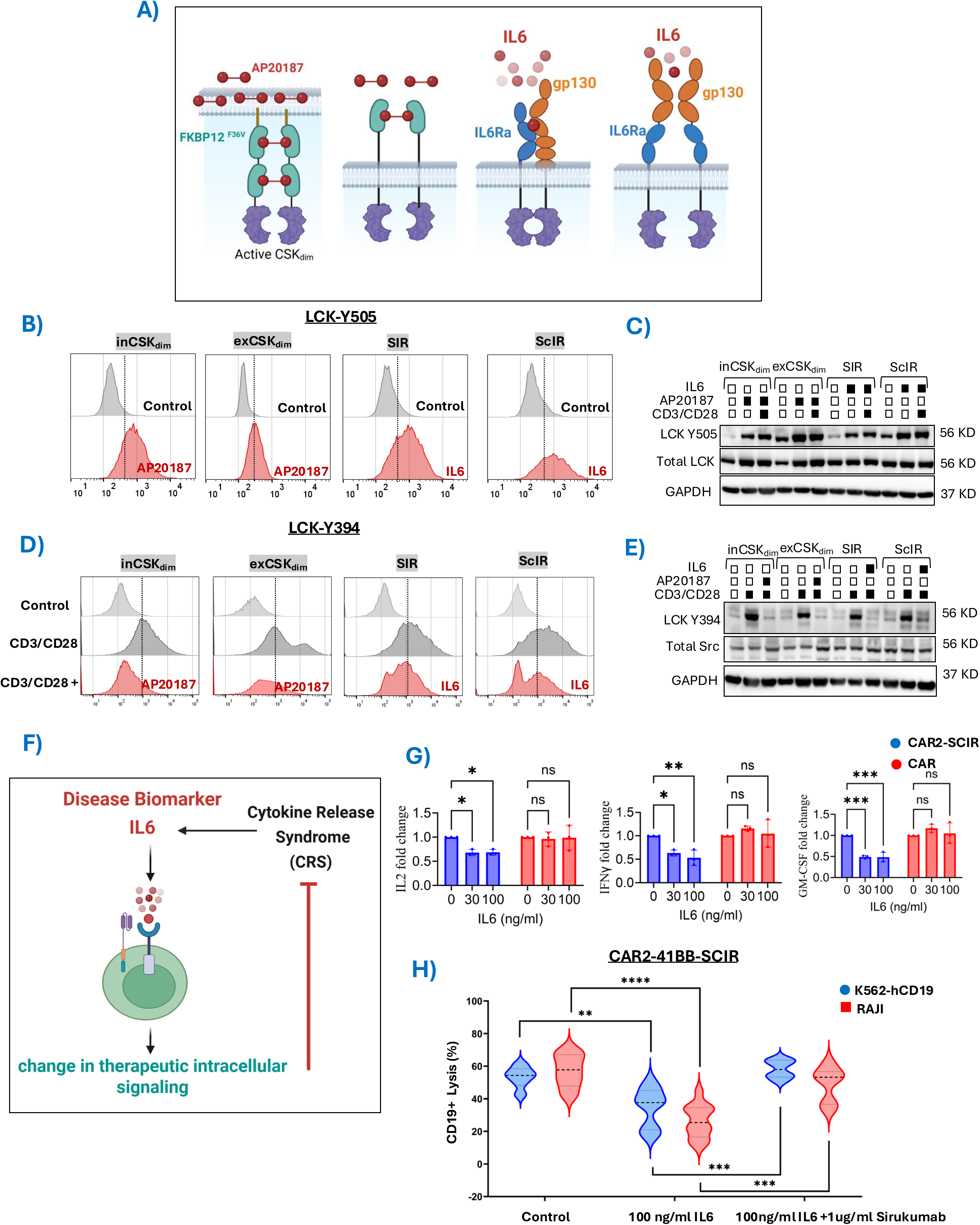
An IL-6-gated single-chain synthetic inhibitory receptor couples extracellular cytokine sensing to CSK-mediated inhibition of SFK signaling and CAR-T function. **A)** Schematic representation of the synthetic CSK receptor architectures used for comparison: chemically inducible intracellular CSKdim (inCSKdim), transmembrane extracellular CSKdim (exCSKdim), the two-chain IL-6-responsive synthetic inhibitory receptor (SIR), and the single-chain inhibitory receptor (scIR). inCSKdim and exCSKdim are activated by AP20187, whereas SIR and scIR use IL-6-derived receptor interactions to promote CSK proximity. **B)** Intracellular phospho-flow cytometry of inhibitory pLCK-Y505 in Jurkat cells expressing inCSKdim, exCSKdim, SIR, or scIR following treatment with the corresponding activating input. Representative histograms show increased pLCK-Y505 following AP20187-mediated activation of inCSKdim/exCSKdim or IL-6-mediated activation of SIR/scIR. **C)** Immunoblot analysis of pLCK-Y505 in Jurkat cells expressing the indicated receptor architectures under the treatment conditions shown. Total LCK and GAPDH serve as controls. **D)** Intracellular phospho-flow cytometry of pLCK-Y394, a marker of active LCK, in Jurkat cells under unstimulated, CD3/CD28-stimulated, and receptor-activated conditions. Activation of chemically gated or IL-6-responsive CSK receptors reduced CD3/CD28-induced pLCK-Y394. **E)** Immunoblot analysis of LCK-Y394 phosphorylation in cells expressing the indicated receptor architectures under the treatment conditions shown, confirming suppression of receptor-induced LCK activation following CSK engagement. **F)** Conceptual schematic of the closed-loop scIR architecture. Extracellular IL-6, an inflammatory cytokine associated with cytokine release syndrome (CRS), is sensed by the engineered receptor and coupled to intracellular CSK-dependent inhibitory signaling, providing a potential cytokine-responsive control mechanism for engineered T cells. **G)** Cytokine production by CAR-T cells with or without scIR following treatment with 0, 30, or 100 ng/mL IL-6. IL-2, IFNγ, and GM-CSF are shown as fold change relative to the corresponding 0 ng/mL IL-6 condition. IL-6 reduced cytokine production in CAR-scIR cells, whereas CAR-only cells did not exhibit the same suppressive response. Data are mean ± s.e.m.; statistical comparisons are indicated in the figure. **H)** IL-6-dependent regulation of CAR-T cytotoxicity and antibody-mediated rescue. CAR-T cells co-expressing scIR were co-cultured with CD19+ K562-hCD19 or RAJI target cells under control conditions, with 100 ng/mL IL-6, or with 100 ng/mL IL-6 plus 1 µg/mL of the IL-6-neutralizing antibody sirukumab. Violin plots show target-cell lysis; dashed lines indicate medians and dotted lines indicate quartiles. IL-6 reduced CAR-T-mediated cytotoxicity, whereas IL-6 neutralization restored cytotoxic function. Statistical comparisons are indicated in the figure; **P < 0.01, ***P < 0.001, ****P < 0.0001.

We first compared whether these receptor architectures could directly engage the endogenous LCK substrate. Chemical activation of inCSKdim and exCSKdim increased inhibitory pLCK-Y505, while IL-6 stimulation similarly increased pLCK-Y505 in both the two-chain SIR and single-chain scIR (Fig. 4B). Immunoblotting independently confirmed increased inhibitory LCK-Y505 phosphorylation following activation of the respective chemical- or cytokine-gated CSK receptors, including the scIR response to IL-6 during CD3/CD28 stimulation (Fig. 4C).

We next examined phosphorylation of LCK-Y394 as a marker of active LCK. CD3/CD28 stimulation increased pLCK-Y394, whereas activation of inCSKdim or exCSKdim with AP20187 markedly reduced this signal. Importantly, IL-6 stimulation of both the SIR and scIR similarly reduced pLCK-Y394 (Fig. 4D). Immunoblot analysis confirmed suppression of receptor-induced LCK-Y394 phosphorylation following activation of the IL-6-responsive CSK receptors (Fig. 4E). Together, these data demonstrate that extracellular IL-6 sensing can be directly coupled to CSK-mediated inhibitory phosphorylation of LCK and suppression of its active state.

We next asked whether this cytokine-gated signaling architecture could regulate downstream CAR-T effector responses in an IL6 dependent manner, potentially forming the basis for a closed loop controller (Fig. 4F). In CAR-T cells co-expressing scIR, addition of 30 or 100 ng/mL IL-6 significantly reduced IL-2, IFNγ, and GM-CSF production relative to the corresponding 0 ng/mL IL-6 condition (Fig. 4G). In contrast, IL-6 did not produce the same suppressive cytokine profile in CAR-T cells lacking scIR. These findings indicate that IL-6-dependent activation of scIR propagates beyond proximal LCK inhibition to suppress multiple CAR-T effector cytokines.

Finally, we evaluated whether IL-6-dependent scIR activation could regulate CAR-mediated cytotoxicity. Treatment with 100 ng/mL IL-6 significantly reduced killing of CD19+ K562-hCD19 and RAJI target cells by CAR-T cells expressing scIR (Fig. 4H). To test whether this suppression depended on extracellular IL-6, we neutralized the cytokine with the anti-IL-6 antibody sirukumab. IL-6 neutralization restored CAR-T cytotoxicity toward control levels, supporting that the inhibitory response was dependent on IL-6 availability rather than a nonspecific loss of CAR-T function.

Detailed domain architectures of the two-chain SIR and single-chain scIR are shown in Supplementary Fig. 5A. The flow cytometry gating strategy used for CAR-T cytotoxicity assays resolved viable effector and target populations and distinguished CAR-only from CAR-scIR effector cells using their respective fluorescent reporters (Supplementary Fig. 5B).

Collectively, these results establish that the CSK kinase domain can be reprogrammed from chemically induced control to extracellular cytokine-gated regulation. The single-chain scIR directly couples IL-6 sensing to inhibitory LCK phosphorylation, reduced LCK activation, and suppression of CAR-T cytokine production and cytotoxicity. This architecture provides a framework for cytokine-responsive control of engineered immune-cell activity and suggests a potential future closed-loop strategy for limiting excessive activation during CRS.

## Discussion

In this study, we show that chemically induced dimerization of the human inhibitory kinase CSK is sufficient to drive inhibitory phosphorylation of its endogenous substrate, LCK. We used this mechanism to engineer a family of synthetic inhibitory receptors that reversibly suppress Src-family kinase (SFK)-dependent signaling in Jurkat cells, primary human T cells, and NK-92 cells. These findings establish two important principles. First, CSK, a cytoplasmic non-receptor kinase typically regulated by adaptor binding and allosteric mechanisms, can be activated through enforced proximity^8,45^. Second, a mechanism often associated with oncogenic kinase activation—forced dimerization—can be redirected to produce inhibitory rather than activating signaling output^18,46,47^.

The intracellular CSK receptor, inCSKdim, provides a rapid and reversible toggle switch for effector functions in immune-cell therapies. Unlike suicide switches, which permanently eliminate therapeutic cells^35,36^, inCSKdim temporarily controls signaling while preserving cell viability and allowing functional recovery after ligand removal. Because it acts on the conserved proximal SFK signaling node^48^, the same construct can suppress activation downstream of endogenous TCRs, CAR-T cells, and CAR-NK cells without redesigning the primary antigen receptor. This “bolt-on” architecture is a major advantage for adapting the platform across different engineered immune-cell therapies. Moreover, inCSKdim is built using only human protein sequences. This limits the potential for an induced immune response to exogenous proteins that are used in other control architectures.

We then extended this open-loop system into an autonomous feedback design by replacing the chemical input with IL-6-sensing receptor domains^49–52^. This strategy converts extracellular IL-6 detection into intracellular CSK activation, allowing immune cells to engage an inhibitory brake in response to a cytokine associated with cytokine release syndrome (CRS). The single-chain IL-6-sensing inhibitory receptor provides proof of concept for a cell-intrinsic closed-loop controller in primary human immune cells, linking a disease-relevant inflammatory signal directly to reversible suppression of effector function.

Several limitations should be addressed before this platform can be considered translationally mature. First, all functional studies were performed *in vitro*, using Jurkat cells, primary human T cells, NK-92 cells, and target-cell co-cultures. These systems establish mechanisms but do not capture the full biology of CRS, including monocyte/macrophage activation, systemic cytokine amplification, tissue trafficking, tumor burden, and antigen persistence. Second, the current scIR requires relatively high IL-6 concentrations, such as 100 ng/mL, to achieve robust cytolytic suppression, we do not formally know what the ideal set point is yet, and while this is in a range of CRS relevant concentrations, further tuning through receptor mutagenesis may prove useful. Future *in vivo* studies will need to determine how much CAR-T or T-cell activity should be suppressed, at what IL-6 threshold, and for how long, to reduce inflammatory toxicity without compromising anti-tumor efficacy.

Overall, this work establishes CSK as an engineerable inhibitory kinase and introduces synthetic inhibitory receptors as a modular strategy for controlling SRC family activation. Beyond therapeutic applications, because CSK is the universal negative regulator of all Src-family kinases, inCSKdim provides a chemically gated tool for acute, reversible perturbation of SFK signaling across diverse cell lineages—from LYN and BLK in B cells,^53^ to HCK and FGR in myeloid cells^54^, to FYN and SRC in non-hematopoietic contexts where genetic or pharmacological perturbation has been confounded by compensation^29^, off-target activity, or developmental adaptation. By converting proximal SFK regulation into a programmable ligand gated mechanism, this platform provides a tool to study SFK biology and a foundation for reversible, cell-preserving, and potentially autonomous control of T-cell and NK-cell therapies. As cell therapies utilize base editing and other irreversible forms of molecular manipulation to supercharge T-cells and promote anti-tumor efficacy, it stands to reason that reversible T-cell brakes made of humanized components and designed to operate independently of the precise CAR or TCR architecture could find broad utility as open or closed loop regulators of a next generation of engineered T-cells that are both more efficacious, but also potentially more risky by virtue of the fact that their genomes have been altered to irreversibly affect efficacy.

## Supplementary Figure

**Supplementary Figure 1.**
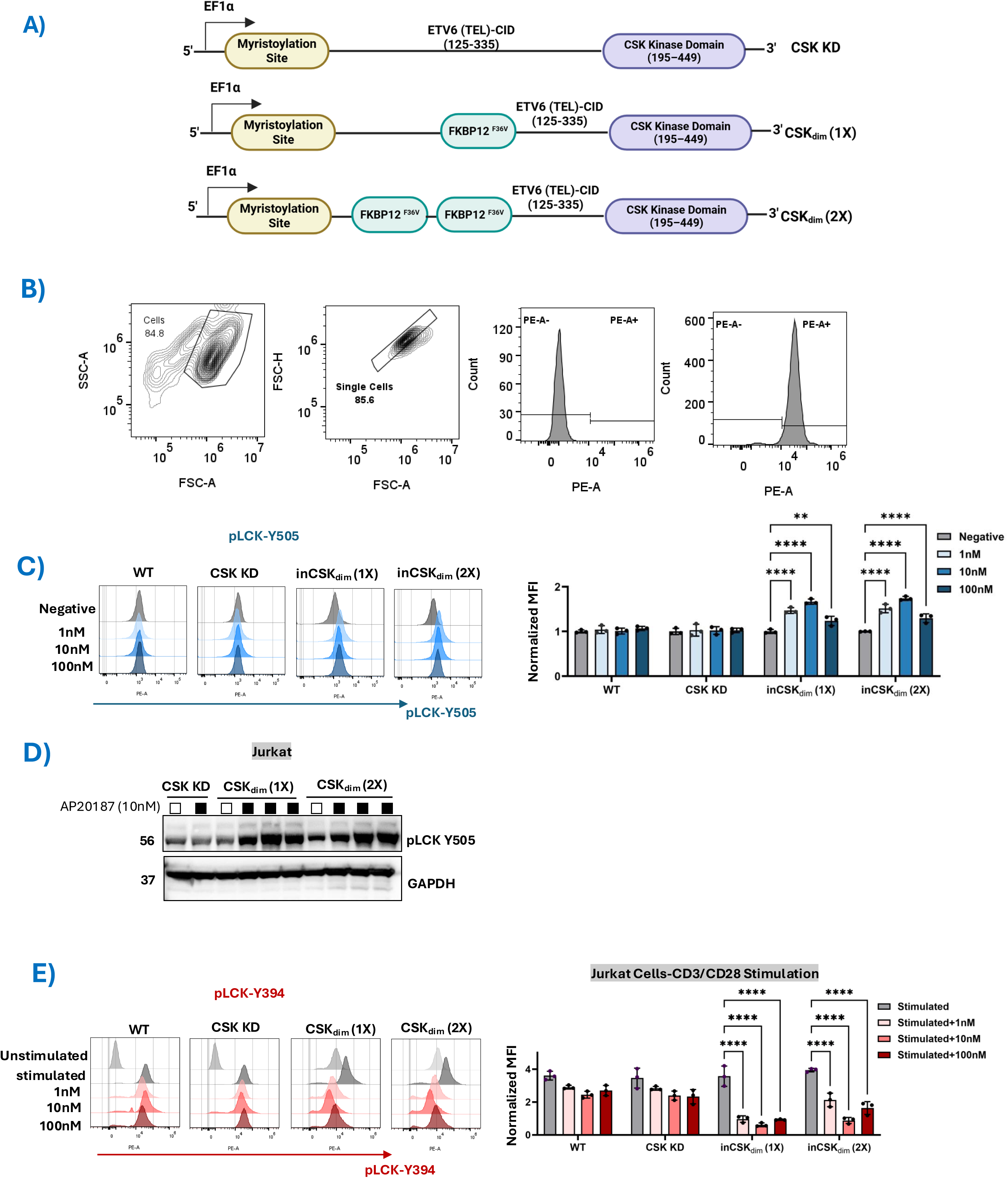
Construct characterization and dose-response analysis of the inCSKdim platform. **A)** Domain architecture of the CSK kinase-domain control (CSK KD), inCSKdim(1X), and inCSKdim(2X) constructs. Constructs contain an N-terminal myristoylation sequence for membrane localization, zero, one, or two FKBP12(F36V) chemically inducible dimerization domains, an ETV6/TEL-CID region (residues 125–335), and the CSK kinase domain (residues 195–449), under control of the EF1α promoter. **B)** Representative flow cytometry gating strategy used for intracellular phospho-flow analyses, including cell and singlet gating followed by selection of the indicated population. **C)** Intracellular phospho-flow analysis of pLCK-Y505 in WT Jurkat cells or cells expressing CSK KD, inCSKdim(1X), or inCSKdim(2X) following treatment with vehicle or increasing concentrations of AP20187 (1, 10, or 100 nM). Representative histograms and normalized MFI are shown. Data are mean ± s.e.m. (n = 3); two-way ANOVA with multiple-comparisons testing, **P < 0.01, ****P < 0.0001. **D)** Immunoblot analysis of pLCK-Y505 in Jurkat cells expressing CSK KD, inCSKdim(1X), or inCSKdim(2X) following treatment with vehicle or AP20187. GAPDH serves as a loading control. **E)** Intracellular phospho-flow analysis of pLCK-Y394 in Jurkat cells expressing the indicated constructs following CD3/CD28 stimulation and treatment with increasing concentrations of AP20187 (1, 10, or 100 nM). Unstimulated cells are shown as a reference. Representative histograms and normalized MFI are shown. Data are mean ± s.e.m. (n = 3); two-way ANOVA with multiple-comparisons testing, ****P < 0.0001.

**Supplementary Figure 2.**
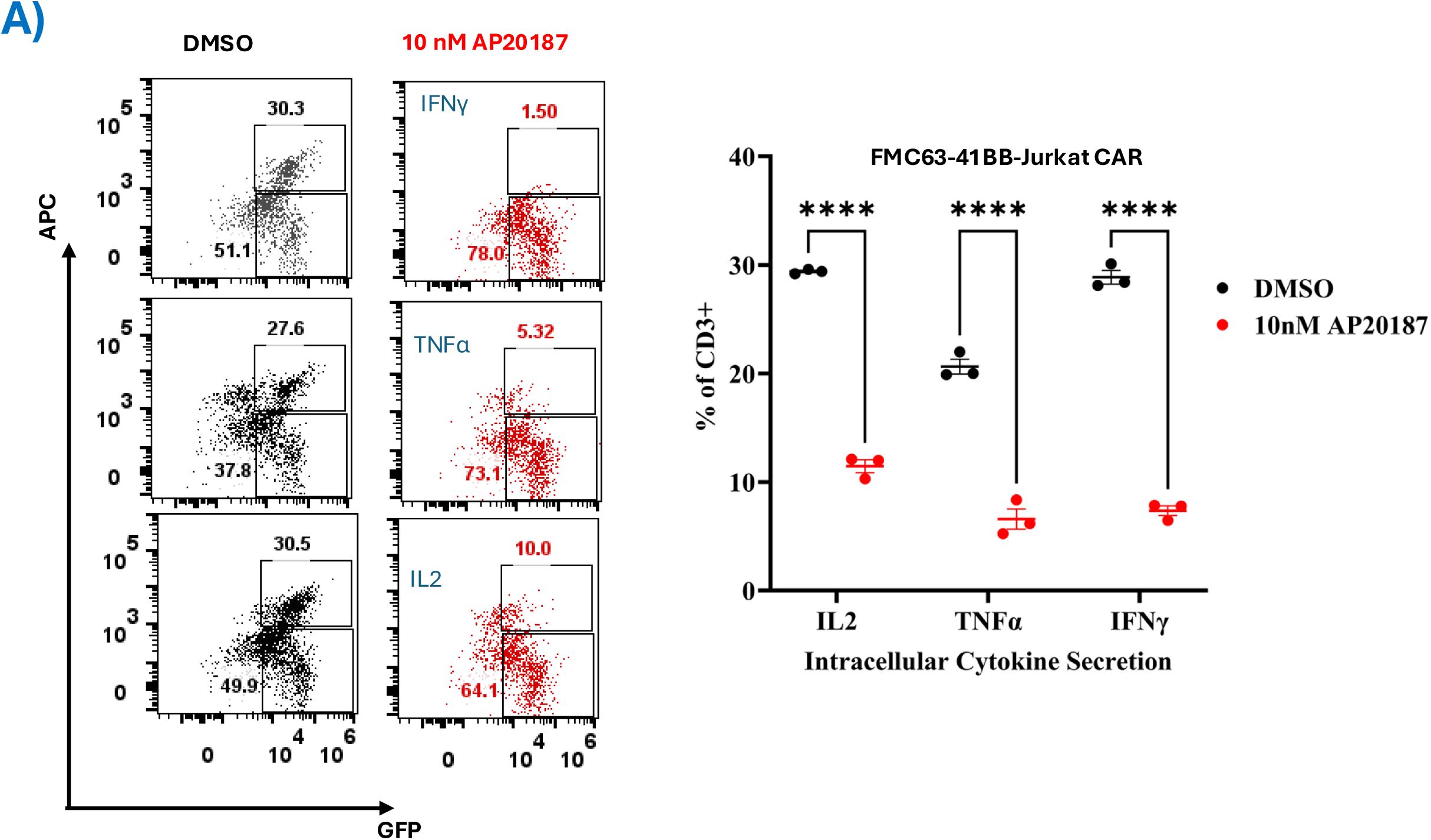
Intracellular cytokine characterization of CSKdim-mediated cytokine suppression. **A)** Intracellular cytokine staining of FMC63-41BB-CD3ζ CAR-expressing Jurkat cells following stimulation with CD19+ target cells in the absence or presence of 10 nM AP20187. Representative flow cytometry plots and quantification of IL-2-, TNFα-, and IFNγ-producing CD3+ cells are shown. Data are mean ± s.e.m.; ****P < 0.0001.

**Supplementary Figure 3.**
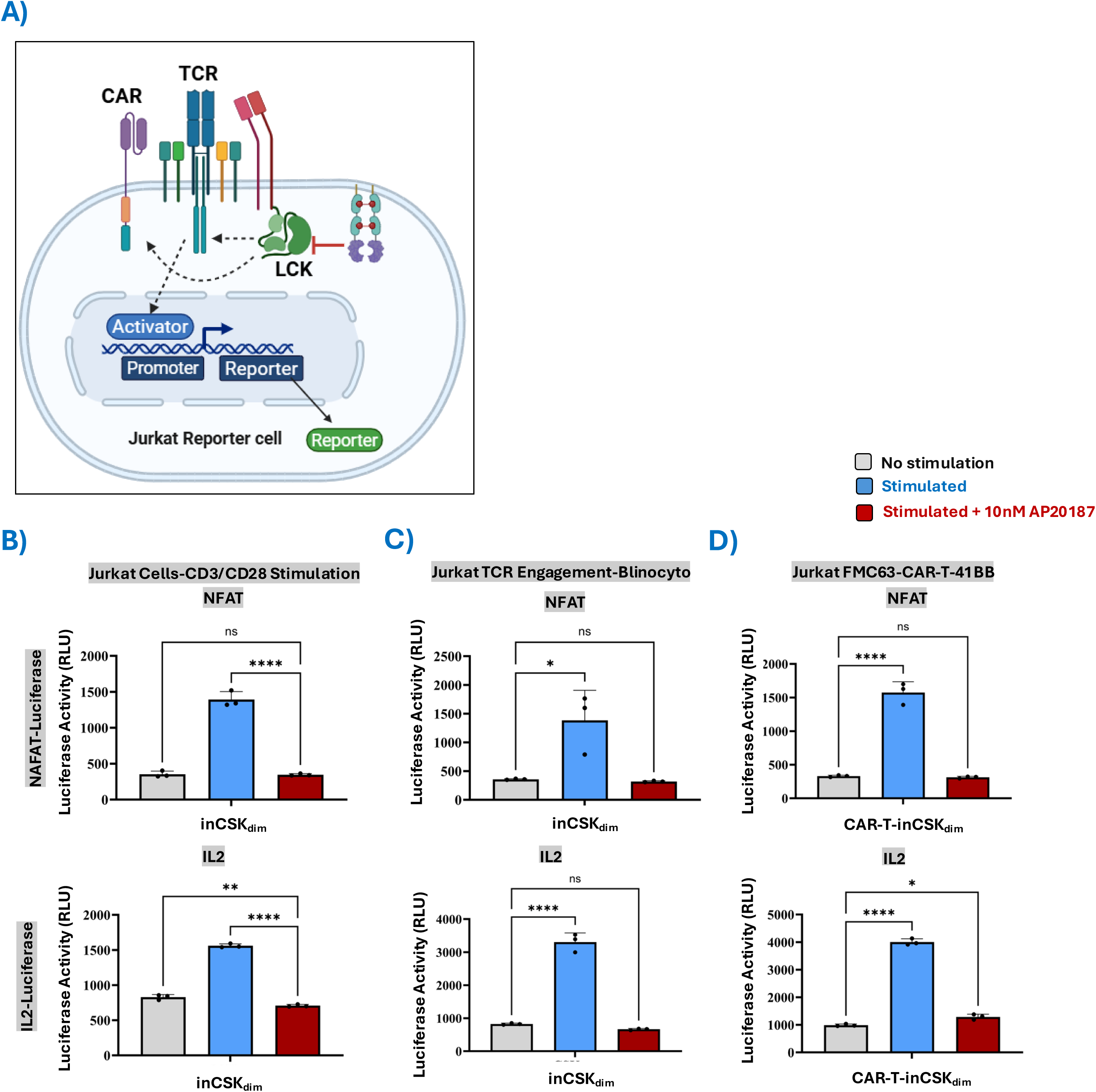
inCSKdim controls transcriptional activation downstream of TCR and CAR signaling. **A)** Schematic illustrating TCR- and CAR-dependent activation of LCK and downstream transcriptional reporter signaling, and inhibition following inCSKdim activation. **B)** NFAT- and IL-2 promoter-driven luciferase activity in inCSKdim-expressing Jurkat cells following CD3/CD28 stimulation in the absence or presence of 10 nM AP20187. **C)** NFAT- and IL-2 promoter-driven luciferase activity following blinatumomab-mediated engagement of endogenous TCR signaling in Jurkat cells co-cultured with CD19+ target cells, with or without 10 nM AP20187. **D)** NFAT- and IL-2 promoter-driven luciferase activity in Jurkat cells co-expressing an FMC63-41BB-CD3ζ CAR and inCSKdim following stimulation with CD19+ target cells, with or without 10 nM AP20187. Data are mean ± s.e.m.; statistical comparisons are indicated in the figure. *P < 0.05, **P < 0.01, ****P < 0.0001; ns, not significant.

**Supplementary Figure 4.**
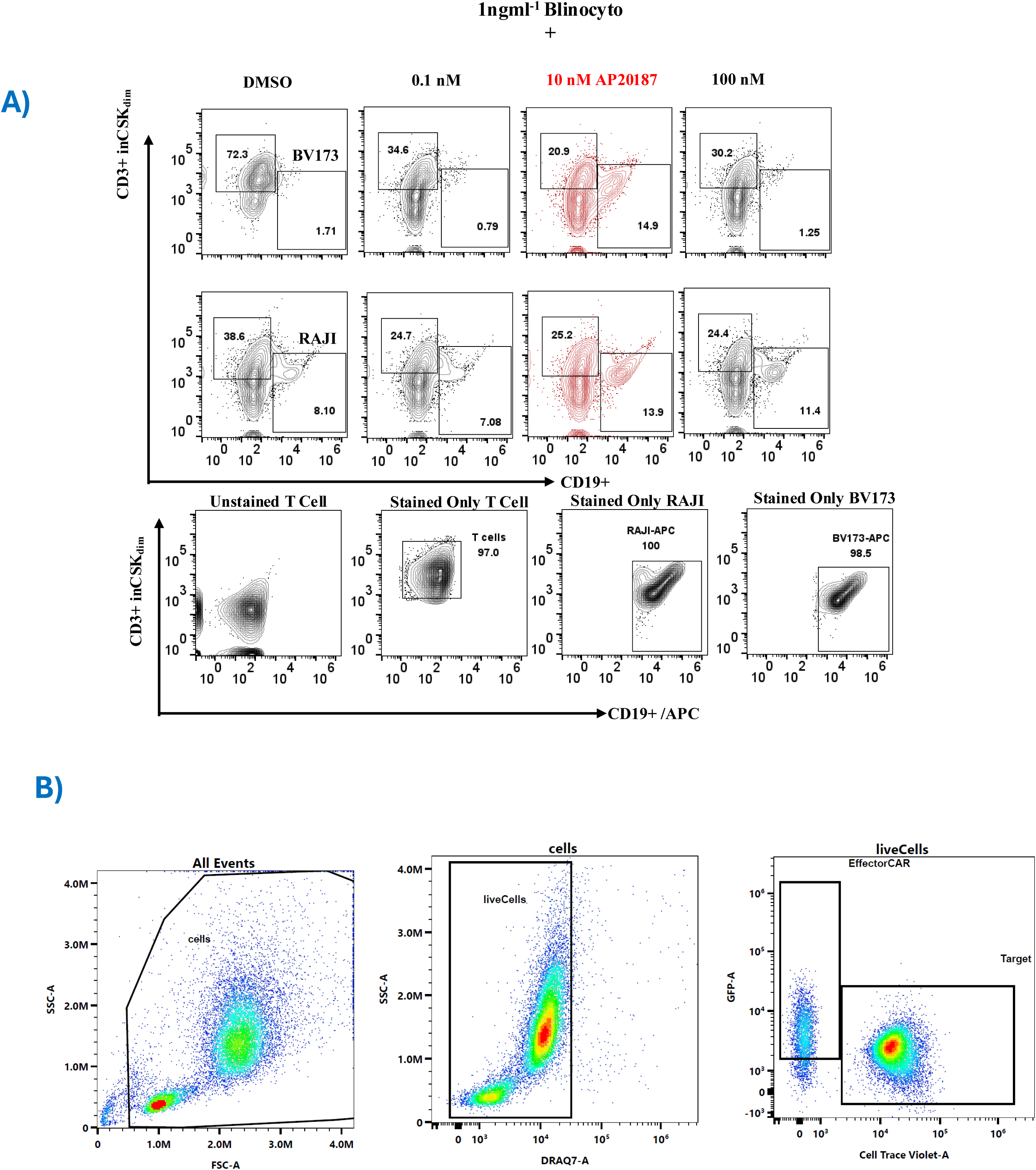
Gating strategy and population resolution for CAR-mediated cytotoxicity assays. **A)** Representative flow cytometry hierarchical gating strategy utilized to quantify *in vitro* CAR-directed cytotoxicity. The primary intact cell population was defined using forward and side scatter area (FSC-A vs. SSC-A). Dead cells were excluded using the viability dye DRAQ7 (DRAQ7-A vs. SSC-A). From the live cell gate, populations were discriminated into effector cells (tracked via a GFP reporter, GFP-A) and target cells (pre-labeled with CellTrace™ Violet, CTV). **B)** Representative contour plots (Effector Cells-GFP vs. Target Cells-CTV) of endpoint co-cultures demonstrating the robust resolution of the effector cell population (green gate), the surviving target cell population (purple gate), and effector-target conjugates (blue gate). Specific target cell lysis for downstream analyses was calculated based on the recovery of the surviving CTV-positive target population relative to control conditions.

**Supplementary Figure 5.**
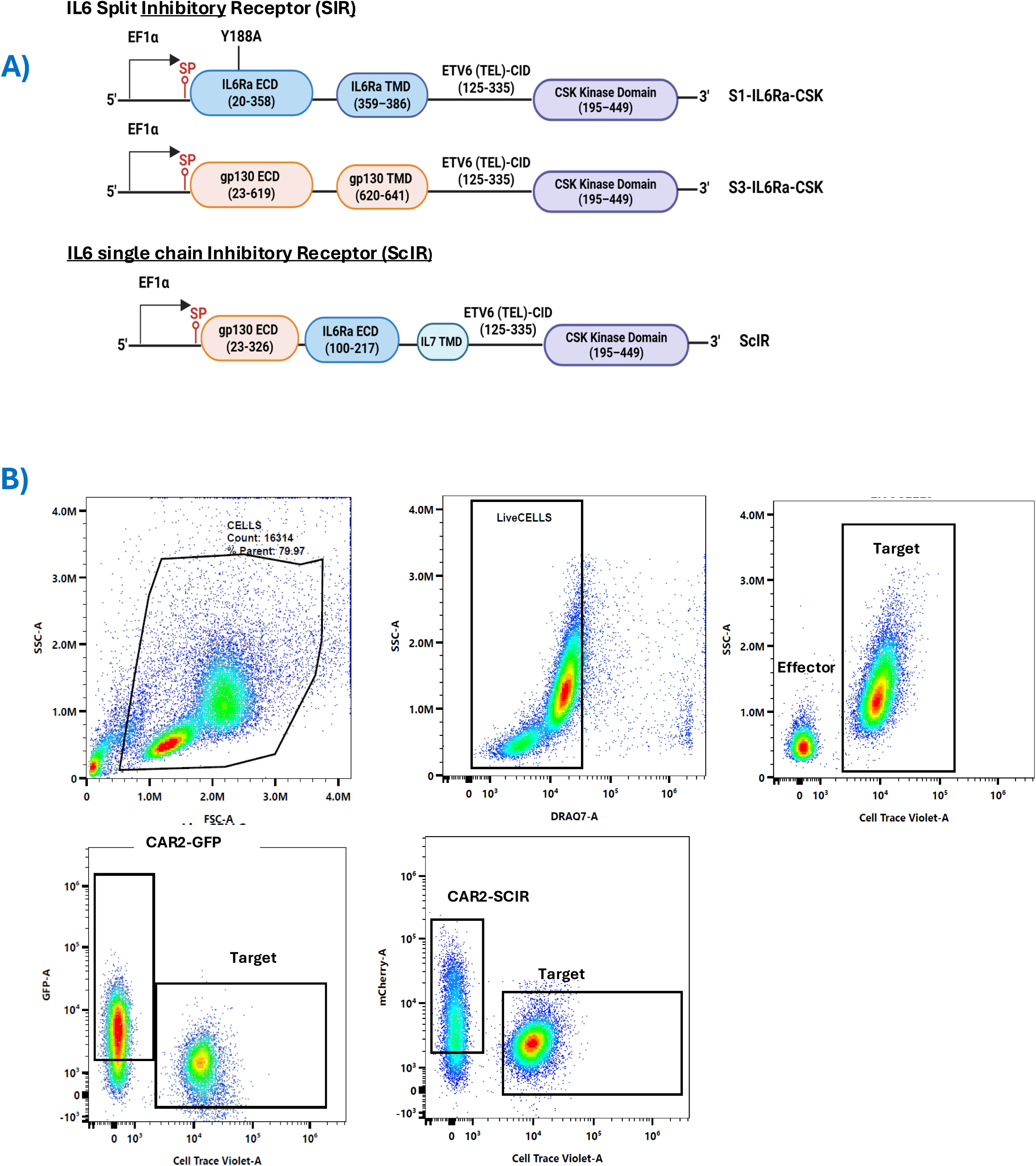
Architecture and cytotoxicity gating strategy for IL-6-responsive synthetic CSK receptors. **A)** Domain organization of the two-chain IL-6-responsive synthetic inhibitory receptor (SIR) and single-chain inhibitory receptor (scIR). The SIR consists of separate IL-6Rα- and gp130-derived extracellular receptor chains linked through their respective The scIR combines gp130- and IL-6Rα-derived extracellular sensing domains within a single polypeptide connected through an IL-7 transmembrane domain and ETV6/TEL-CID region to the CSK kinase domain. **B)** Representative flow cytometry gating strategy used to quantify CAR-T-mediated cytotoxicity. Intact cells were identified by forward and side scatter, followed by exclusion of DRAQ7+ dead cells. CellTrace Violet (CTV)-labeled target cells were subsequently distinguished from effector cells, and CAR-only and CAR-scIR effector populations were identified using GFP and mCherry reporters, respectively.

## Declarations

## Ethics approval

This study involved no animal experiments and no research with human participants. All experiments were performed in vitro using established cell lines and commercially obtained, de-identified cryopreserved human peripheral blood mononuclear cells (Astarte Biologics, Bothell, WA). Because these cells were commercially sourced and de-identified, and the investigators had no interaction with the donor and no access to identifiable private information, their use does not meet the regulatory definition of human subjects research and did not require Institutional Review Board review.

## Methods

### Cell lines and culture conditions

Jurkat T cells (clone E6-1; ATCC, cat. #TIB-152), Jurkat NFAT-luciferase reporter cells, and Jurkat IL-2-promoter-luciferase reporter cells were maintained in RPMI-1640 medium (Gibco, cat. #11875093) supplemented with 10% (v/v) heat-inactivated fetal bovine serum (FBS; Gibco, cat. #10438026), 100 U/mL penicillin and 100 µg/mL streptomycin (Gibco, cat. #15140122), and 2 mM L-glutamine (Gibco, cat. #25030081); this formulation is referred to as complete RPMI. BV173 Philadelphia chromosome-positive B-cell acute lymphoblastic leukemia cells (DSMZ, cat. #ACC-21), RAJI Burkitt lymphoma cells (ATCC, cat. #CCL-86), K562 chronic myelogenous leukemia cells (ATCC, cat. #CCL-243), and CD19-transduced K562-hCD19 cells (laboratory stock) were cultured in complete RPMI. NK-92 cells (ATCC, cat. #CRL-2407) were maintained in Alpha-MEM (Gibco, cat. #12571063) supplemented with 12.5% horse serum (Gibco, cat. #16050130), 12.5% FBS, 0.2 mM inositol, 0.1 mM 2-mercaptoethanol, 0.02 mM folic acid, and 100 IU/mL recombinant human IL-2 (PeproTech, cat. #200-02). HEK293T-Lentix cells (Takara, cat. #632180) and HEK293-hCD19 cells (laboratory stock; CD19 stably expressed under the CMV promoter) were maintained in DMEM (Gibco, cat. #11965092) supplemented with 10% FBS, 2 mM L-glutamine, and 100 U/mL penicillin/100 µg/mL streptomycin (complete DMEM).

All cells were maintained at 37 °C in a humidified incubator with 5% CO2 and passaged every 2-3 days. Adherent lines were passaged at 70-80% confluency, and suspension lines were maintained at 0.5-2 × 10^6 cells/mL. Cell lines were screened for mycoplasma contamination using the MycoAlert Mycoplasma Detection Kit (Lonza, cat. #LT07-318) and confirmed negative prior to experimentation. Low-passage cells (passages 2-8 after thawing) were used throughout the study.

### Primary human T cell isolation, expansion, and activation

Cryopreserved human peripheral blood mononuclear cells (PBMCs; Astarte Biologics, Bothell, WA) were thawed rapidly in a 37 °C water bath until a small ice crystal remained and transferred dropwise into pre-warmed ImmunoCult-XF T Cell Expansion Medium (STEMCELL Technologies, cat. #10981). Cell aggregates were dispersed with DNase I (STEMCELL Technologies, cat. #07900) at 100 µg/mL for 15 min at room temperature, followed by filtration through a 70-µm cell strainer (Corning, cat. #352350) and two washes in complete RPMI.

CD3+ T cells were enriched by negative immunomagnetic selection using the EasySep Human T Cell Isolation Kit (STEMCELL Technologies, cat. #19051) according to the manufacturer’s tube-based protocol. PBMCs were resuspended at 5 × 10^7 cells/mL in EasySep Buffer (PBS containing 2% FBS and 1 mM EDTA), incubated with the kit-supplied Isolation Cocktail for 5 min at room temperature, and then incubated with streptavidin-coated magnetic RapidSpheres for 3 min. Tubes were placed in the EasySep magnet for 3 min, and the unbound T cell-enriched fraction was decanted. The magnetic capture was repeated once. Recovered pan-T cells exceeded 95% purity by post-isolation flow cytometric assessment of CD3 expression.

Negatively selected T cells were further enriched for live cells using the EasySep Dead Cell Removal (Annexin V) Kit (STEMCELL Technologies, cat. #17899). Live-enriched T cells were maintained in ImmunoCult-XF T Cell Expansion Medium supplemented with recombinant human IL-2, IL-7, and IL-15 (STEMCELL Technologies) at 10 ng/mL each. For activation before lentiviral transduction, T cells were stimulated for 48 h with ImmunoCult Human CD3/CD28 T Cell Activator (STEMCELL Technologies, cat. #10971) at 25 µL/mL in ImmunoCult-XF medium with the IL-2/IL-7/IL-15 cytokine cocktail.

### Plasmid construction and lentiviral vectors

Construct sequences were synthesized as codon-optimized gene fragments by GeneUniversal and assembled into the pLVX backbone by Gibson assembly. Construct identity was verified by whole-plasmid Nanopore sequencing (Plasmidsaurus). A complete list of construct sequences, domain boundaries, residue ranges, and tags is provided in Supplementary Table 1.

The optimized intracellular CSK dimerization receptor, referred to as inCSKdim, comprises the following N- to C-terminal elements: a 16-amino-acid Src-derived myristoylation signal (MGSSKSKPKDPSQRSR), two tandem FKBP12F36V/DmrB chemically inducible dimerization domains separated by a Gly-Gly linker, a TEL/ETV6-derived structural linker corresponding to residues 125-335 of human ETV6, and the human CSK kinase domain (residues 195-449). The inCSKdim(1X) construct contains one FKBP12F36V domain, and the CSK KD control contains the myristoylation signal and CSK kinase domain without dimerization modules or TEL linker. The exCSKdim transmembrane variant displays two FKBP12F36V domains extracellularly through a CD8α signal peptide and CD8α transmembrane segment, with the CSK kinase domain on the cytoplasmic side.

The IL-6 split inhibitory receptor (SIR) consists of two separately encoded receptor chains. The S1-IL6Rα-CSK chain contains a signal peptide, the IL-6Rα ectodomain (residues 20-358), the IL-6Rα transmembrane domain (residues 359-386), the ETV6/TEL-CID linker (residues 125-335), and the CSK kinase domain (residues 195-449). The S3-gp130-CSK chain has an analogous architecture containing the gp130 ectodomain (residues 23-619), gp130 transmembrane domain (residues 620-641), ETV6/TEL-CID linker, and CSK kinase domain. The SIR-Y188A specificity-control variant contains a Y188A substitution in the IL-6Rα ectodomain at the IL-6-binding interface, introduced by site-directed mutagenesis. The single-chain inhibitory receptor (scIR) consolidates IL-6 sensing into a single polypeptide comprising signal peptide, gp130 ectodomain (residues 23-326), IL-6Rα ectodomain (residues 100-217), IL-7 transmembrane domain, ETV6/TEL-CID linker, and CSK kinase domain.

The FMC63 anti-CD19 CAR is a second-generation CAR comprising, from N to C terminus, the GM-CSF receptor alpha-chain signal peptide, FMC63 anti-CD19 scFv in VL-(Gly4Ser)3-VH orientation, CD8α hinge and transmembrane domain, 4-1BB/CD137 intracellular costimulatory domain, CD3ζ intracellular activation domain, T2A self-cleaving peptide, and eGFP reporter for transduction tracking. NFAT-luciferase and IL-2 promoter-luciferase reporter constructs were obtained as lentiviral vectors from laboratory stocks. Jurkat-shLCK and Jurkat-shCSK knockdown lines were obtained from existing laboratory stocks.

### Lentiviral particle production and titering

Lentiviral particles were produced in HEK293T-Lentix cells by transient co-transfection of the transfer plasmid with psPAX2 (Addgene #12260) and pMD2.G (Addgene #12259). HEK293T cells were seeded at 4 × 10^6^ cells per 10-cm dish 24 h before transfection in complete DMEM and co-transfected with 10 µg transfer plasmid, 7.5 µg psPAX2, and 2.5 µg pMD2.G complexed with Mirus TransIT-LT1 (Mirus, cat. #MIR2300) in Opti-MEM I (Gibco, cat. #31985070). Medium was replaced after 12-16 h. Viral supernatants were collected 48 and 72 h after transfection, pooled, clarified by centrifugation at 500 × g for 5 min, filtered through a 0.45-µm low-protein-binding PVDF filter (Millipore, cat. #SLHV033RS), concentrated with Lenti-X Concentrator (Takara, cat. #631231), aliquoted, snap-frozen, and stored at -80 °C.

Functional viral titers were determined by transduction of HEK293T cells with serial dilutions of concentrated lentivirus. Cells were seeded at 1 × 10^5^ cells per well in 24-well plates and transduced in complete DMEM. Medium was replaced after 16 h, and transduction efficiency was measured 72 h later by flow cytometry using the construct-specific reporter. The dilution producing 20-30% transduction efficiency was used to calculate functional titer as: transduction units/mL = (fraction transduced × cell number at transduction) / viral volume added. Functional titers were used to calculate viral volumes for the target multiplicity of infection (MOI).

### Lentiviral transduction of cell lines and primary T cells

Jurkat cells were transduced by spinoculation. Cells (5 × 10^5^) in 0.5 mL complete RPMI were mixed with 0.5 mL viral supernatant containing 8 µg/mL polybrene (Sigma-Aldrich, cat. #TR-1003) in a 12-well plate and centrifuged at 1,000 × g for 15 min at 32 °C. Medium was replaced 24 h after transduction. CSKdim, CSK KD, and related constructs were selected 72 h after transduction with puromycin (Gibco, cat. #A1113803) at 0.5-1 µg/mL for 10 days with medium replacement every 2-3 days. FMC63 CAR-expressing cells were enriched by sorting GFP+ events. Cells co-expressing CSKdim and FMC63 CAR were generated by co-transduction, puromycin selection for CSKdim, and GFP sorting for CAR expression. K562-hCD19, HEK293-hCD19, and NK-92 cells were transduced by the same spinoculation workflow, with NK-92 cells transduced in Alpha-MEM and enriched by puromycin selection followed by GFP sorting when applicable.

Primary T cells were transduced using a RetroNectin-based spinoculation protocol. Non-tissue-culture-treated 12-well plates (Corning, cat. #3737) were coated overnight at 4 °C with RetroNectin (Takara, cat. #T100A/B) at 20 µg/mL in sterile PBS, blocked with PBS containing 2% BSA (Sigma-Aldrich, cat. #A9647), and washed once with PBS. Lentiviral stocks were diluted in PBS and applied to coated wells at empirically determined MOIs: FMC63 CAR at MOI 4-5 and CSKdim, CSK KD, SIR, and scIR constructs at MOI 2-3. Viral particles were bound to RetroNectin-coated wells by centrifugation at 1,500 × g for 2 h at 32 °C. Activated T cells (1 × 10 per well) were then added in ImmunoCult-XF medium with IL-2/IL-7/IL-15 and centrifuged at 1,200 × g for 1 h at 32 °C. Cells were cultured for 48 h, refreshed with cytokine-containing ImmunoCult-XF medium on day 1, and resuspended in fresh medium on day 2. CSKdim-transduced T cells were selected with puromycin at 1 µg/mL for 7 days, with medium replacement every 2-3 days. After selection or expansion, cells were live-enriched using the EasySep Dead Cell Removal Kit.

For scIR closed-loop CAR-T experiments, primary T cells were co-transduced with the FMC63 CAR (eGFP marker) and scIR (mCherry marker) by RetroNectin co-transduction. GFP+ mCherry+ double-positive cells were enriched 5-7 days after transduction by FACS at the Pennsylvania State University Flow Cytometry Core Facility, collecting the top 50% of double-positive events ranked by combined fluorescence intensity. Sort buffer was PBS with 2% FBS, 10 mM HEPES, and 25 ng/mL recombinant IL-2; collection medium was ImmunoCult-XF with 100 U/mL IL-2. Sorted cells were washed, resuspended at 1 × 10^6^ cells/mL in ImmunoCult-XF with IL-2/IL-7/IL-15, and rested for 10-14 days before functional assays.

### Chemical dimerizer, washout ligand, IL-6, and antibody neutralization

AP20187/ B/B Homodimerizer was obtained from Takara Bio (cat. #635058) as a 500 µM stock in ethanol and stored at -20 °C. Working dilutions were prepared fresh in pre-warmed medium immediately before use. The final ethanol concentration did not exceed 0.02% (v/v). Unless otherwise indicated, inCSKdim- or exCSKdim-expressing cells were pre-incubated with AP20187 for 24 h before pLCK signaling, reporter, cytokine, or cytotoxicity readouts, and AP20187 was maintained during stimulation or co-culture.

The B/B Washout Ligand was obtained from Takara Bio (cat. #635057) and used at 1 µM. For washout experiments, cells were pelleted at 300 × g for 5 min, AP20187-containing medium was removed, and cells were resuspended in complete RPMI containing 1 µM B/B Washout Ligand for 10 min at 37 °C. Cells were then pelleted, washed twice in fresh complete RPMI without dimerizer or washout ligand, and resuspended in fresh medium under the indicated post-washout stimulation conditions.

Recombinant human IL-6 was obtained from PeproTech (cat. #200-06). For IL-6-responsive SIR/scIR signaling, cytokine, and cytotoxicity experiments, cells were pre-incubated with IL-6 for 24 h before stimulation or co-culture setup unless otherwise stated. Sirukumab was obtained from MedChemExpress (cat. #HY-P99316) and used at 1 µg/mL for IL-6 neutralization in scIR CAR-T cytotoxicity assays. IL-6 and sirukumab were pre-incubated together for 30 min at 37 °C before addition to co-cultures when antibody neutralization was tested.

### Immunoblotting

Cells were harvested by centrifugation at 500 × g for 2 min, washed once in ice-cold PBS, and lysed in MERK PhosphoSafe Extraction Buffer (Thermo Fisher) supplemented with 1× Halt protease and phosphatase inhibitor cocktail (Thermo Fisher, cat. #78440) and 1 mM PMSF (Sigma-Aldrich, cat. #P7626). Lysates were incubated on ice for 30 min with intermittent vortexing and cleared by centrifugation at 16,000 × g for 15 min at 4 °C. Protein concentration was measured using the Pierce BCA Protein Assay Kit (Thermo Fisher, cat. #23225).

Cleared lysates were normalized to equal protein concentration, mixed with 4× LDS sample buffer (Thermo Fisher) containing reducing agent, denatured at 95 °C for 5 min, and resolved on Bolt 4-12% Bis-Tris gradient gels (Thermo Fisher) in 1× MOPS SDS Running Buffer. Equal protein amounts (5-8 µg per lane) were loaded unless otherwise indicated. Proteins were transferred to 0.2-µm PVDF membranes (Thermo Fisher) by wet transfer overnight at 15 V and 4 °C in Invitrogen transfer buffer containing 10% methanol.

Membranes were blocked in 5% (w/v) BSA in TBS-T for 1 h at room temperature and incubated overnight at 4 °C with primary antibodies diluted in 5% BSA/TBS-T. Membranes were cut at indicated molecular weight markers before phospho-specific or total-protein antibody incubation when needed for simultaneous detection. HRP-conjugated secondary antibodies were incubated for 1 h at room temperature in 5% BSA/TBS-T. Membranes were developed with SuperSignal West Pico PLUS chemiluminescent substrate (Thermo Fisher, cat. #34580) and imaged on a ChemiDoc MP imaging system (Bio-Rad). Where indicated, membranes were stripped with Restore Western Blot Stripping Buffer (Thermo Fisher, cat. #21059) for 15 min at room temperature and re-probed.

For AP20187- or IL-6-induced phospho-LCK readouts, Jurkat cells stably expressing the indicated receptor were pre-incubated for 24 h with 10 nM AP20187 or recombinant human IL-6, respectively. For pLCK-Y394 readouts during active TCR engagement, CD3/CD28 stimulation was performed at the end of the pre-incubation period for 10-15 min as indicated in the figure legends before harvest and lysis. For immunoblot loading/normalization controls, pLCK-Y505 blots were probed for total LCK, whereas pLCK-Y394 blots were probed for total Src. For pLCK-Y394 immunoblotting, either the R&D Systems anti-pLCK-Y394 antibody or the BioLegend PhosphoPair Lck Antibody Set was used in the indicated experiments.

### Antibodies and key reagents

Antibodies and key staining/detection reagents used for immunoblotting, phospho-flow cytometry, intracellular cytokine staining, cytotoxicity gating, and reporter assays are listed below.

| **Reagent/target** | **Application** | **Supplier** | **Catalog number** | **Clone/ conjugate** | **Dilution/use** |
|---|---|---|---|---|---|
| pLCK-Y505 | Immunoblot | Cell Signaling Technology | 2751 | Rabbit phospho-specific | 1:5,000 |
| pLCK-Y394 | Immunoblot | R&D Systems | MAB7500 | Mouse phospho-specific | 1:5,000 |
| pLCK-Y394 | Immunoblot; indicated experiments | BioLegend | 699954 | PhosphoPair Lck Antibody Set; LCK-01/A18002D | 1:3,000 |
| Total LCK | Immunoblot; pLCK-Y505 loading/normalization control | Cell Signaling Technology | 2657 | Mouse monoclonal | 1:5,000 |
| Total Src | Immunoblot; pLCK-Y394 loading/normalization control | Cell Signaling Technology | 2108 | Rabbit antibody | 1:5,000 |
| Total CSK | Immunoblot | Cell Signaling Technology | 4980 | Rabbit antibody | 1:1,000 |
| pCSK-Y304 | Immunoblot | Invitrogen | 44-406G | Rabbit phospho-specific | 1:300 |
| GAPDH | Immunoblot | Cell Signaling Technology | 5174 | Rabbit antibody | 1:7,000 |
| Anti-rabbit IgG-HRP | Immunoblot secondary | Cell Signaling Technology | 7074 | HRP-conjugated | 1:10,000 |
| Anti-mouse IgG-HRP | Immunoblot secondary | Cell Signaling Technology | 7076 | HRP-conjugated | 1:10,000 |
| pLCK-Y505 | Phospho-flow | BioLegend | 699704 | PE, clone A17013A | 1:500 |
| pLCK-Y394 | Phospho-flow | BioLegend | 933104 | PE, clone 18002D | 1:500 |
| IL-2 | Intracellular cytokine staining | BioLegend | 500310 | APC, clone MQ1-17H12 | 1:500 |
| TNFα | Intracellular cytokine staining | BioLegend | 502912 | APC, clone MAb11 | 1:500 |
| IFNγ | Intracellular cytokine staining | BioLegend | 502512 | APC, clone 4S.B3 | 1:500 |
| CD19 | Surface staining/cytotoxicity | BioLegend | 302212 | APC, clone HIB19 | 1:100 |
| Brefeldin A | Protein transport inhibitor | BioLegend | 420601 | Unconjugated reagent | 10 µg/mL |
| Monensin | Protein transport inhibitor | BioLegend | 420701 | Unconjugated reagent | 2 µM |
| BD Cytofix/Cytoperm | ICS fixation/permeabilization | BD Biosciences | 554714 | Kit | Per manufacturer protocol |
| CellTrace Violet | Target-cell labeling | Invitrogen/ Thermo Fisher | C34557 | CTV dye | 0.1 µM |
| CellTrace Far Red | Target-cell labeling | Invitrogen/ Thermo Fisher | C34564 | Far Red dye | 0.1 µM |
| CellTracker Green | Effector-cell labeling | Invitrogen/ Thermo Fisher | C2925 | CTG dye | 0.1 µM |
| DRAQ7 | Viability dye | Invitrogen/ Thermo Fisher | D15105 | Far-red viability dye | 0.5 µM |
| ONE-Glo Luciferase Assay System | Luciferase assay | Promega | E6110 | Luminescent substrate/reagent | Per manufacturer protocol |
| NanoLuc luciferase | NanoBRET donor | Promega | N1521 | NanoLuc vector/reagent | As described |
| NanoBRET Nano-Glo substrate | NanoBRET assay | Promega | N1571 | Substrate | Per manufacturer protocol |
| Human IL-2 ELISA Kit with Pre-coated Plates | ELISA | BioLegend | 431807 | LEGEND MAX kit | Per manufacturer protocol |
| High Sensitivity Human IFNγ ELISA Kit with Pre-coated Plates | ELISA | BioLegend | 430117 | LEGEND MAX kit | Per manufacturer protocol |

### Intracellular phospho-flow cytometry

Jurkat cells stably expressing the indicated constructs were resuspended at 1 × 10^6^ cells/mL in RPMI containing 0.5% FBS and pre-incubated for 24 h with AP20187 or IL-6 as indicated. For pLCK-Y505 basal-state readouts, cells were fixed directly without TCR stimulation. For pLCK-Y394 stimulated-state readouts, pretreated cells were stimulated with ImmunoCult CD3/CD28 Activator (STEMCELL Technologies, cat. #10971) at 25 µL/mL for 10 min at 37 °C before fixation. pCSK-Y304 phospho-flow experiments used AP20187 treatment conditions indicated in the corresponding figure legend.

Stimulation was terminated by addition of pre-warmed 4% paraformaldehyde (BioLegend fixation buffer, cat. #420801) in PBS to a final concentration of 2%, followed by incubation at 37 °C for 30 min. Cells were permeabilized by gradual addition of BioLegend Intracellular Staining Buffer (cat. #421002), incubated on ice for 30 min, and washed twice in FACS buffer (BioLegend Cell Staining Buffer, cat. #420201). Permeabilized cells were stained overnight at 4 °C protected from light with PE-conjugated anti-pLCK-Y505 (BioLegend, cat. #699704, clone A17013A) or PE-conjugated anti-pLCK-Y394 (BioLegend, cat. #933104, clone 18002D).

Stained cells were washed 3 times, resuspended in FACS buffer, and acquired on a BD LSRFortessa flow cytometer at the Pennsylvania State University Flow Cytometry Core Facility. At least 10,000 events per condition were acquired. Data were analyzed in FlowJo v10. Median fluorescence intensity (MFI) of the PE channel was extracted and normalized to the indicated control condition within each construct.

### NanoBRET assay for IL-6-induced SIR assembly

To assess IL-6-induced proximity of the two-chain SIR, the S1 chain was fused at its C terminus to NanoLuc luciferase (Promega, cat. #N1521) as the BRET donor, and the S3 chain was fused at its C terminus to HaloTag as the BRET acceptor. HEK293T cells were seeded in white 96-well plates at 4 × 10^4 cells/well in 100 µL complete DMEM and co-transfected the following day with S1-NanoLuc and S3-HaloTag plasmids at a 1:10 donor:acceptor ratio using TransIT-LT1. Twenty-four hours after transfection, HaloTag ligand HL618 was added at 100 nM and incubated for 16 h. Cells were then washed twice with PBS and treated with recombinant human IL-6 (PeproTech, cat. #200-06) at 0, 3, or 10 ng/mL in serum-free RPMI for 1 h at 37 °C. NanoBRET Nano-Glo substrate (Promega, cat. #N1571) was added according to the manufacturer’s protocol. Donor emission at 450 nm and acceptor emission at 610 nm were measured on a plate reader. BRET signal is reported as ΔmBU = [(BRET ratio at indicated IL-6 dose) - (BRET ratio at 0 ng/mL IL-6)] × 1,000.

### Multiplex cytokine profiling

Concentrations of 15 cytokines (GM-CSF, IFNγ, IL-1β, IL-1RA, IL-2, IL-4, IL-5, IL-6, IL-8, IL-10, IL-12p40, IL-12p70, IL-13, MCP-1/CCL2, and TNFα) were measured by Eve Technologies using the Human Focused 15-Plex Discovery Assay on tissue/cell-culture supernatants. For the inCSKdim Jurkat cytokine dose-response experiment, Jurkat T cells stably expressing inCSKdim were pretreated with AP20187 at the indicated concentration (0, 0.1, 10, or 100 nM) for 24 h and stimulated with CD3/CD28 activator for an additional 24 h before supernatant collection. For scIR CAR-T cytokine experiments, CAR-only or CAR-scIR cells were pre-incubated with IL-6 at the indicated concentration for 24 h before co-culture stimulation, and supernatants were collected as indicated in the figure legend. Concentrations were calculated against kit-supplied standards by Eve Technologies and returned as raw pg/mL values and then normalized to no IL6/ dimerizer condition.

For heatmap visualization of the scIR CAR-T cytokine experiment, cytokine values were normalized to the corresponding 0 ng/mL IL-6 condition within each construct and plotted as log2 fold change. Experimentally added IL-6 was excluded from interpretation as a secreted cytokine output when indicated.

### ELISA quantification of secreted IL-2 and IFNγ

Secreted human IL-2 and IFNγ were measured using BioLegend LEGEND MAX ELISA kits with pre-coated plates: Human IL-2 ELISA Kit with Pre-coated Plates (BioLegend, cat. #431807) and High Sensitivity Human IFNγ ELISA Kit with Pre-coated Plates (BioLegend, cat. #430117). Samples were thawed on ice, vortexed briefly, and applied to the pre-coated 96-well plates according to the manufacturer’s protocols. Standard curves were prepared from kit-supplied recombinant cytokine standards. Plates were read at 450 nm with 540 nm reference correction, and concentrations were calculated by 4-parameter logistic regression. Fold change was calculated relative to the indicated unstimulated or stimulation-only control. ELISA samples were run in technical triplicate unless otherwise stated. For CAR-T/target-cell ELISA experiments, effector and target cells were combined at a 10:1 effector-to-target ratio.

### CD3/CD28 stimulation, dimerizer treatment, and washout assays

For reversibility experiments, Jurkat or primary T cells stably expressing inCSKdim were seeded at 1-2 × 10^5 cells per well in 96-well round-bottom plates in 200 µL complete RPMI. Cells were pre-incubated with 10 nM AP20187 for 24 h at 37 °C and then stimulated with either Dynabeads Human T-Activator CD3/CD28 (Thermo Fisher, cat. #11131D) at a 1:5 bead-to-cell ratio or ImmunoCult Human CD3/CD28 T Cell Activator (STEMCELL Technologies, cat. #10971) at 25 µL/mL. AP20187 was maintained during the stimulation period.

For washout conditions, cells were washed for 10 min in 1 µM B/B Washout Ligand as described above and then re-cultured for 16 h in fresh complete RPMI containing the original CD3/CD28 stimulus but no AP20187. Stimulation-only and stimulation + AP20187-throughout controls were processed in parallel without washout. Supernatants were collected by centrifugation at 300 × g for 5 min and stored at -80 °C until ELISA analysis. For CAR-T cytokine ELISA washout assays, the same design was used except that CD19+ BV173 target cells were used as the stimulus at a 10:1 effector-to-target ratio in place of CD3/CD28 stimulation.

### NFAT and IL-2 promoter luciferase reporter assays

Jurkat NFAT-luciferase or IL-2-promoter-luciferase reporter cells stably expressing inCSKdim were used to quantify transcriptional activation downstream of TCR or CAR signaling. Reporter cells were seeded in white opaque 96-well plates (Corning, cat. #3917) in complete RPMI and pre-incubated with 10 nM AP20187 or vehicle for 24 h before stimulation. Cells were then stimulated for 48 h at 37 °C under one of three modalities: CD3/CD28 stimulation, blinatumomab-mediated TCR engagement, or CAR-mediated target recognition.

For CD3/CD28 stimulation, reporter cells were stimulated with Dynabeads Human T-Activator CD3/CD28 (Thermo Fisher, cat. #11131D) at a 1:5 bead-to-cell ratio. For blinatumomab-mediated TCR engagement, reporter cells were co-cultured with CD19+ target cells at a 1:2 effector-to-target ratio in the presence of 1 ng/mL blinatumomab (Blincyto). For CAR-mediated reporter activation, Jurkat reporter cells expressing the FMC63-41BB-CD3ζ CAR and inCSKdim were co-cultured with CD19+ BV173 targets at a 1:2 effector-to-target ratio.

Luciferase activity was measured using the ONE-Glo Luciferase Assay System (Promega, cat. #E6110) according to the manufacturer’s protocol. Luminescence was recorded on a plate reader and reported as relative light units (RLU) without normalization to a constitutive reporter.

### In vitro cytotoxicity assays

For cytotoxicity assays, effector cells were pre-incubated with the relevant inhibitory input for 24 h before co-culture setup. inCSKdim-expressing effector cells were pre-incubated with AP20187 or vehicle, and scIR-expressing effector cells were pre-incubated with IL-6 or control medium. Unless otherwise indicated, cytotoxicity effector/target co-cultures were set up at a 10:1 effector-to-target ratio in complete RPMI.

For blinatumomab-mediated TCR killing assays, inCSKdim-expressing primary T cells were co-cultured with CD19+ BV173 or RAJI target cells at a 10:1 effector-to-target ratio in the presence of 1 ng/mL blinatumomab and the indicated AP20187 dose (DMSO, 0.1, 10, or 100 nM). Co-cultures were incubated for 72 h before flow cytometric quantification of remaining CD19+ target cells. In surface-staining versions of this assay, T cells were labeled with CellTracker Green (Invitrogen/Thermo Fisher, cat. #C2925), and targets were identified by anti-CD19-APC staining (BioLegend, cat. #302212, clone HIB19).

For CAR-T and CAR-NK inCSKdim killing assays, target cells were labeled with CellTrace Violet (Invitrogen/Thermo Fisher, cat. #C34557) or CellTrace Far Red (Invitrogen/Thermo Fisher, cat. #C34564) as indicated, washed, and co-cultured with FMC63-CAR-T or FMC63-CAR-NK-92 effectors at a 10:1 effector-to-target ratio in the absence or presence of 10 nM AP20187 for 72 h. For CAR-NK assays, NK-92 cells were maintained without exogenous IL-2 during the killing co-culture.

For CAR-T cytotoxicity washout assays, inCSKdim-expressing CAR-T cells were pre-incubated with 10 nM AP20187 for 24 h and seeded at a 10:1 effector-to-target ratio onto adherent HEK293-hCD19 target cells in complete RPMI with AP20187 maintained. At day 2, target cell counts were measured after detaching adherent targets with trypsin-EDTA. AP20187 was then displaced by a 10-min wash with 1 µM B/B Washout Ligand, fresh HEK293-hCD19 targets were re-seeded, and the co-culture was continued without AP20187 to day 4. Target cell counts were measured again at day 4. No-effector control wells were included for lysis calculations.

For closed-loop scIR CAR-T cytotoxicity assays, primary T cells co-expressing FMC63 CAR and scIR were pre-incubated for 24 h with control medium, 100 ng/mL recombinant human IL-6, or 100 ng/mL IL-6 pre-complexed with 1 µg/mL sirukumab. K562-hCD19 or RAJI target cells were labeled with CellTrace Violet, combined with effectors at a 10:1 effector-to-target ratio, and incubated for 48 h. DRAQ7 viability dye was added directly to each well 15 min before acquisition. Samples were acquired on a Cytek Aurora flow cytometer using volumetric flow and a fixed sample volume per well. Specific lysis (%) was calculated as: [1 - (live target-cell count in effector-containing well / live target-cell count in no-effector control well)] × 100.

### Cytotoxicity flow cytometry and gating

Target cells were labeled with CellTrace Violet or CellTrace Far Red according to the manufacturer’s protocol before co-culture. At the assay endpoint, DRAQ7 (Invitrogen/Thermo Fisher, cat. #D15105) was added to identify dead cells in no-wash assays. Samples were acquired using volumetric flow with a fixed sample volume per well when absolute target-cell recovery was required.

The general gating hierarchy was: FSC-A versus SSC-A to select intact cells, FSC-H versus FSC-A to select singlets, exclusion of DRAQ7+ dead cells when viability dye was used, and separation of fluorescent reporter-positive effector cells from CellTrace-labeled target cells. For CAR-only versus CAR-scIR experiments, CAR-expressing effector cells were identified by GFP and CAR-scIR double-positive cells were identified by GFP and mCherry. Effector-target conjugates were identified as double-positive events when present and excluded from surviving target-cell counts unless otherwise indicated. Specific lysis was calculated from the recovery of live labeled target cells relative to no-effector control wells.

### Intracellular cytokine staining

For intracellular cytokine staining, FMC63 CAR-Jurkat effector cells co-expressing inCSKdim were pre-incubated with 10 nM AP20187 or vehicle for 24 h at 37 °C. CD19+ BV173 target cells were then added at a 10:1 effector-to-target ratio under CAR-activating conditions. Brefeldin A (BioLegend, cat. #420601) and monensin (BioLegend, cat. #420701) were added during the final 4 h of stimulation at final concentrations of 10 µg/mL and 2 µM, respectively, to block cytokine secretion and accumulate intracellular cytokines.

Cells were harvested, washed in PBS, and fixed/permeabilized using the BD Cytofix/Cytoperm Fixation/Permeabilization Kit (BD Biosciences, cat. #554714) according to the manufacturer’s protocol. Cells were stained in 1× Perm/Wash buffer for 30 min at 4 °C with APC-conjugated antibodies against human IL-2 (BioLegend, cat. #500310, clone MQ1-17H12), TNFα (BioLegend, cat. #502912, clone MAb11), or IFNγ (BioLegend, cat. #502511 or #502512, clone 4S.B3; catalog number depending on vial size). Cells were washed twice in Perm/Wash buffer, resuspended in FACS buffer, and acquired by flow cytometry. Data were analyzed in FlowJo using the hierarchy FSC-A/SSC-A → singlets → GFP+ CAR effector cells → cytokine-positive events.

### Statistical analysis

Statistical analyses were performed using GraphPad Prism. Data are presented as mean ± s.e.m. unless otherwise indicated. Pairwise comparisons between two groups were tested using two-tailed unpaired Student’s t-tests when appropriate. Multi-group comparisons across construct and treatment conditions were tested by one-way or two-way ANOVA with Tukey’s, Dunnett’s, or Šídák’s correction for multiple comparisons as indicated in the figure legends. For IL-6/scIR cytokine analyses, raw pg/mL values were analyzed by two-way ANOVA with receptor status and IL-6 concentration as factors; heatmaps were used for visualization of log2 fold change. P values are denoted as: ns P > 0.05; * P < 0.05; ** P < 0.01; *** P < 0.001; **** P < 0.0001. No data points were excluded from analysis.

### Software and data analysis

Flow cytometric data were analyzed in FlowJo v10 (BD Biosciences), SpectroFlo v3 (Cytek Biosciences), or both depending on the instrument used. Immunoblot images were quantified in Fiji/ImageJ v2.x (NIH) when densitometry was performed. Data were curated in Microsoft Excel and visualized in GraphPad Prism. Plate-reader luminescence and absorbance data were analyzed in Prism. Plasmid designs were generated in Benchling, synthesized by GeneUniversal, validated by whole-plasmid Nanopore sequencing through Plasmidsaurus, and aligned to the in silico design in Benchling. Schematic figures were generated in BioRender.

### Constructs Sequences

| Name of Construct | AA sequence | Description |
|---|---|---|
| inCSKdim (1X)-TEL linker | MGSSKSKPKDPSQRSRGVQVETISPGDGRTFPKRGQTCVVHYTGMLEDGKKVDSSRDRNKPFKFMLGKQEVIRGWEEGVAQMSVGQRAKLTISPDYAYGATGHPGIIPPHATLVFDVELLKLEKPRILFSPFFHPGNSIHTQPEVILHQNHEEDNCVQRTPRPSVDNVHHNPPTIELLHRSRSPITTNHRPSPDPEQRPLRSPLDNMIRRLSPAERAQGPRPHQENNHQESYPLSVSPMENNHCPASSESHPKPSSPRQESTRVIQLMPSPIMHPLILNPRHSVDFKQSRLSEDGLHREGKPINLSHREDLAYMNHIMVSVSPPEEHAMPIGRIADLKLLQTIGKGEFGDVMLGDYRGNKVAVKCIKNDATAQAFLAEASVMTQLRHSNLVQLLGVIVEEKGGLYIVTEYMAKGSLVDYLRSRGRSVLGGDCLLKFSLDVCEAMEYLEGNNFVHRDLAARNVLVSEDNVAKVSDFGLTKEASSTQDTGKLPVKWTAPEALREKKFSTKSDVWSFGILLWEIYSFGRVPYPRIPLKDVVPRVEKGYKMDAPDGCPPAVYEVMKNCWHLDAAMRPSFLQLREQLEHIKTHELH | Myristylation site FKBP12<sup>F36V</sup> TEL CSK kinase domain |
| inCSKdim (2X)-TEL linker | MGSSKSKPKDPSQRSRGVQVETISPGDGRTFPKRGQTCVVHYTGMLEDGKKVDSSRDRNKPFKFMLGKQEVIRGWEEGVAQMSVGQRAKLTISPDYAYGATGHPGIIPPHATLVFDVELLKLETRGVQVETISPGDGRTFPKRGQTCVVHYTGMLEDGKKVDSSRDRNKPFKFMLGKQEVIRGWEEGVAQMSVGQRAKLTISPDYAYGATGHPGIIPPHATLVFDVELLKLEKPRILFSPFFHPGNSIHTQPEVILHQNHEEDNCVQRTPRPSVDNVHHNPPTIELLHRSRSPITTNHRPSPDPEQRPLRSPLDNMIRRLSPAERAQGPRPHQENNHQESYPLSVSPMENNHCPASSESHPKPSSPRQESTRVIQLMPSPIMHPLILNPRHSVDFKQSRLSEDGLHREGKPINLSHREDLAYMNHIMVSVSPPEEHAMPIGRIADLKLLQTIGKGEFGDVMLGDYRGNKVAVKCIKNDATAQAFLAEASVMTQLRHSNLVQLLGVIVEEKGGLYIVTEYMAKGSLVDYLRSRGRSVLGGDCLLKFSLDVCEAMEYLEGNNFVHRDLAARNVLVSEDNVAKVSDFGLTKEASSTQDTGKLPVKWTAPEALREKKFSTKSDVWSFGILLWEIYSFGRVPYPRIPLKDVVPRVEKGYKMDAPDGCPPAVYEVMKNCWHLDAAMRPSFLQLREQLEHIKTHELH | Myristylation site 2x FKBP12<sup>F36V</sup> TEL CSK kinase domain |
| inCSKdim (2X)-G4S3 | MGSSKSKPKDPSQRSRGVQVETISPGDGRTFPKRGQTCVVHYTGMLEDGKKVDSSRDRNKPFKFMLGKQEVIRGWEEGVAQMSVGQRAKLTISPDYAYGATGHPGIIPPHATLVFDVELLKLETRGVQVETISPGDGRTFPKRGQTCVVHYTGMLEDGKKVDSSRDRNKPFKFMLGKQEVIRGWEEGVAQMSVGQRAKLTISPDYAYGATGHPGIIPPHATLVFDVELLKLEGGGSGGGSGGGSLKLLQTIGKGEFGDVMLGDYRGNKVAVKCIKNDATAQAFLAEASVMTQLRHSNLVQLLGVIVEEKGGLYIVTEYMAKGSLVDYLRSRGRSVLGGDCLLKFSLDVCEAMEYLEGNNFVHRDLAARNVLVSEDNVAKVSDFGLTKEASSTQDTGKLPVKWTAPEALREKKFSTKSDVWSFGILLWEIYSFGRVPYPRIPLKDVVPRVEKGYKMDAPDGCPPAVYEVMKNCWHLDAAMRPSFLQLREQLEHIKTHELH | Myristylation site 2x FKBP12<sup>F36V</sup> (G<sub>3</sub>S)<sub>4</sub> CSK kinase domain |
| CSK KD | LKLLQTIGKGEFGDVMLGDYRGNKVAVKCIKNDATAQAFLAEASVMTQLRHSNLVQLLGVIVEEKGGLYIVTEYMAKGSLVDYLRSRGRSVLGGDCLLKFSLDVCEAMEYLEGNNFVHRDLAARNVLVSEDNVAKVSDFGLTKEASSTQDTGKLPVKWTAPEALREKKFSTKSDVWSFGILLWEIYSFGRVPYPRIPLKDVVPRVEKGYKMDAPDGCPPAVYEVMKNCWHLDAAMRPSFLQLREQLEHIKTHELH | CSK kinase domain |
| S1-IL6Ra-CSK PART of SIR | MLAVGCALLAALLAAPGAALAPRRCPAQEVARGVLTSLPGDSVTLTCPGVEPEDNATVHWVLRKPAAGSHPSRWAGMGRRLLLRSVQLHDSGNYSCYRAGRPAGTVHLLVDVPPEEPQLSCFRKSPLSNVVCEWGPRSTPSLTTKAVLLVRKFQNSPAEDFQEPCQYSQESQKFSCQLAVPEGD**SSFY**IVSMCVASSVGSKFSKTQTFQGCGILQPDPPANITVTAVARNPRWLSVTWQDPHSWNSSFYRLRFELRYRAERSKTFTTWMVKDLQHHCVIHDAWSGLRHVVQLRAQEEFGQGEWSEWSPEAMGTPWTESRSPPAENEVSTPMQALTTNKDDDNILFRDSANATSLPVQDSSSVPLPTFLVAGGSLAFGTLLCIAIVLKPRILFSPFFHPGNSIHTQPEVILHQNHEEDNCVQRTPRPSVDNVHHNPPTIELLHRSRSPITTNHRPSPDPEQRPLRSPLDNMIRRLSPAERAQGPRPHQENNHQESYPLSVSPMENNHCPASSESHPKPSSPRQESTRVIQLMPSPIMHPLILNPRHSVDFKQSRLSEDGLHREGKPINLSHREDLAYMNHIMVSVSPPEEHAMPIGRIADLKLLQTIGKGEFGDVMLGDYRGNKVAVKCIKNDATAQAFLAEASVMTQLRHSNLVQLLGVIVEEKGGLYIVTEYMAKGSLVDYLRSRGRSVLGGDCLLKFSLDVCEAMEYLEGNNFVHRDLAARNVLVSEDNVAKVSDFGLTKEASSTQDTGKLPVKWTAPEALREKKFSTKSDVWSFGILLWEIYSFGRVPYPRIPLKDVVPRVEKGYKMDAPDGCPPAVYEVMKNCWHLDAAMRPSFLQLREQLEHIKTHELH | hIL6Ra Extracellular domain- hIL6Ra Transmembrane domain-TEL linker- CSK kinase domain<br>mutation in<br>S186A<br>**Y188A** |
| S3-GP130-CSK PART of SIR | MLTLQTWLVQALFIFLTTESTGELLDPCGYISPESPVVQLHSNFTAVCVLKEKCMDYFHVNANYIVWKTNHFTIPKEQYTIINRTASSVTFTDIASLNIQLTCNILTFGQLEQNVYGITIISGLPPEKPKNLSCIVNEGKKMRCEWDGGRETHLETNFTLKSEWATHKFADCKAMLTLQTWLVQALFIFLTTESTGKRDTPTSCTVDYSTVYFVNIEVWVEAENALGKVTSDHINFDPVYKVKPNPPHNLSVINSEELSSILKLTWTNPSIKSVIILKYNIQYRTKDASTWSQIPPEDTASTRSSFTVQDLKPFTEYVFRIRCMKEDGKGYWSDWSEEASGITYEDRPSKAPSFWYKIDPSHTQGYRTVQLVWKTLPPFEANGKILDYEVTLTRWKSHLQNYTVNATKLTVNLTNDRYLATLTVRNLVGKSDAAVLTIPACDFQATHPVMDLKAFPKDNMLWVEWTTPRESVKKYILEWCVLSDKAPCITDWQQEDGTVHRTYLRGNLAESKCYLITVTPVYADGPGSPESIKAYLKQAPPSKGPTVRTKKVGKNEAVLEWDQLPVDVQNGFIRNYTIFYRTIIGNETAVNVDSSHTEYTLSSLTSDTLYMVRMAAYTDEGGKDGPEFTFTTPKFAQGEIEAIVVPVCLAFLLTTLLGVLFCFKPRILFSPFFHPGNSIHTQPEVILHQNHEEDNCVQRTPRPSVDNVHHNPPTIELLHRSRSPITTNHRPSPDPEQRPLRSPLDNMIRRLSPAERAQGPRPHQENNHQESYPLSVSPMENNHCPASSESHPKPSSPRQESTRVIQLMPSPIMHPLILNPRHSVDFKQSRLSEDGLHREGKPINLSHREDLAYMNHIMVSVSPPEEHAMPIGRIADLKLLQTIGKGEFGDVMLGDYRGNKVAVKCIKNDATAQAFLAEASVMTQLRHSNLVQLLGVIVEEKGGLYIVTEYMAKGSLVDYLRSRGRSVLGGDCLLKFSLDVCEAMEYLEGNNFVHRDLAARNVLVSEDNVAKVSDFGLTKEASSTQDTGKLPVKWTAPEALREKKFSTKSDVWSFGILLWEIYSFGRVPYPRIPLKDVVPRVEKGYKMDAPDGCPPAVYEVMKNCWHLDAAMRPSFLQLREQLEHIKTHELH | Signalpeptide-gp130 extracellular domain-TEL linker- CSK kinase domain |
| SCIR | MLTLQTWLVQALFIFLTTESTGELLDPCGYISPESPVVQLHSNFTAVCVLKEKCMDYFHVNANYIVWKTNHFTIPKEQYTIINRTASSVTFTDIASLNIQLTCNILTFGQLEQNVYGITIISGLPPEKPKNLSCIVNEGKKMRCEWDGGRETHLETNFTLKSEWATHKFADCKAKRDTPTSCTVDYSTVYFVNIEVWVEAENALGKVTSDHINFDPVYKVKPNPPHNLSVINSEELSSILKLTWTNPSIKSVIILKYNIQYRTKDASTWSQIPPEDTASTRSSFTVQDLKPFTEYVFRIRCMKEDGKGYWSDWSEEASGITYEDRPGSAGSAAGSGEFVDVPPEEPQLSCFRKSPLSNVGSAGSAAGSGEFVDVPPEEPQLSCFRKSPLSNVVCEWGPRSTPSLTTKAVLLVRKFQNSPAEDFQEPCQYSQESQKFSCQLAVPEGD**SSFY**IVSMCVASSVGSKFSKTQTFQGCGILQPDPPANITVTAVARNPRWLSVTWQDPHSWN**SSFY**RLRFELRYRAERSKTFTTWMVKDLQHHCVIHDAWSGLRHVVQLRAQEEFGQGEWSEWSPEAMGTPWTESRSPPAENEVSTPMQALTTNKDDDNILFRDSANATSLPVQDSSSVPLPAAANNSSGEMDPILLPPCLTISILSFFSVALLVILACVLWKPRILFSPFFHPGNSIHTQPEVILHQNHEEDNCVQRTPRPSVDNVHHNPPTIELLHRSRSPITTNHRPSPDPEQRPLRSPLDNMIRRLSPAERAQGPRPHQENNHQESYPLSVSPMENNHCPASSESHPKPSSPRQESTRVIQLMPSPIMHPLILNPRHSVDFKQSRLSEDGLHREGKPINLSHREDLAYMNHIMVSVSPPEEHAMPIGRIADLKLLQTIGKGEFGDVMLGDYRGNKVAVKCIKNDATAQAFLAEASVMTQLRHSNLVQLLGVIVEEKGGLYIVTEYMAKGSLVDYLRSRGRSVLGGDCLLKFSLDVCEAMEYLEGNNFVHRDLAARNVLVSEDNVAKVSDFGLTKEASSTQDTGKLPVKWTAPEALREKKFSTKSDVWSFGILLWEIYSFGRVPYPRIPLKDVVPRVEKGYKMDAPDGCPPAVYEVMKNCWHLDAAMRPSFLQLREQLEHIKTHELH | signalPeptide-GP130-linker-IL6Ralinker-IL7TM-TEL linker- CSK kinase domain |

